# Meningeal regulatory T cells brake tauopathy

**DOI:** 10.64898/2026.12.09.772567

**Authors:** Miguel Marin-Rodero, Yongyi Li, Hao Hu, Hector Ferrando-Gomez, Peter Bor-Chian Lin, Prabal Sharma, Derek H. Oakley, Bradley T. Hyman, Jason D. Ulrich, Christophe Benoist, Diane Mathis, David M. Holtzman

**Author notes:** Correspondence: Diane Mathis; David M. Holtzman. These authors contributed equally (Miguel Marin-Rodero, Yongyi Li). These authors contributed equally (Diane Mathis, David M. Holtzman).

## Abstract

There is growing evidence that over-exuberant T-cell responses drive the neurodegeneration characteristic of individuals with tauopathies. The regulatory deficiencies permitting such a response remain largely uncharacterized. We tested the hypothesis that a deficit in the representation and/or function of meningeal regulatory-T (Treg) cells underlies neuropathology in the TE4 tauopathy model. The major immunological anomaly in the meninges of symptomatic TE4 males was an under-representation of meningeal Treg cells, particularly those producing IL-10. Age-matched females, which develop an attenuated, delayed tauopathy lacked these defects. Specific depletion of activated meningeal Treg cells in TE4 females augmented the accumulation of IFN-γ–producing T cells, hippocampal tau deposition, entorhinal-piriform cortex atrophy and neuronal loss. Human dura from autopsy subjects with primary tauopathies also showed reduced Treg-cell representations. These findings identify Treg cells within the brain borders as restraints on tau-driven cascades of neuroinflammation and neurodegeneration.

## INTRODUCTION

Neurodegenerative diseases are a heterogeneous group of disorders united by progressive aggregation of misfolded proteins, synaptic dysfunction and neuronal loss ^1^. Alzheimer’s disease (AD), the most common form of dementia and one whose prevalence is rising as populations age, is characterized by extracellular deposition of amyloid-β (Aβ) and intraneuronal neurofibrillary tangles of hyperphosphorylated, aggregated tau ^2–4^. But tau aggregation is not confined to AD. It is the defining lesion of primary tauopathies such as progressive supranuclear palsy (PSP), corticobasal degeneration (CBD), Pick’s disease and a substantial subset of frontotemporal lobar degeneration (FTLD-tau) ^1^, amongst others. In AD, the two lesions are not equivalent predictors of the clinical course: Aβ deposition saturates early and correlates only loosely with cognitive decline, whereas the stereotypical regional spread of tau pathology tracks closely with symptom onset and progression ^5–7^. Tau is thus the lesion most tightly coupled to the clinical expression of disease, in AD and the primary tauopathies alike.

Over the past two decades, the neurodegeneration field’s perspective has transitioned from inflammation being a mere bystander to disease to it being one of the disease drivers – it is now considered to be a hallmark of both protein-aggregate spreading and neuropathology ^1,8–11^. Inflammation’s scope extends well beyond the microglial risk alleles and microglia and astrocyte activation that have dominated research efforts for many years, now encompassing meningeal lymphatic dysfunction, infiltration of peripheral lymphocytes into the brain parenchyma, and faulty adult neurogenesis ^1,8–18^. For example, T cells have drawn increasing interest of late: scarce in healthy brain tissue, they accumulate, in both mice and humans, in the very regions where disease-associated protein aggregates form, and their presence tracks with neuronal damage ^8,14,19–23^. Relatedly, T cells reactive to disease-associated self-proteins have been detected in the peripheral blood and cerebrospinal fluid (CSF) of individuals with neurodegenerative diseases, including Aβ-reactive cells in AD patients ^24^, α-synuclein–specific cells in Parkinson’s disease (PD) patients ^25^ and C9orf72-specific CD4^+^ T cells in amyotrophic lateral sclerosis (ALS) patients ^26^.

We were struck by the convergent results from two unconnected studies recently published. First, in a model of primary tauopathy, P301S tau transgenic mice, CD8^+^ T cells aberrantly accumulated in the hippocampus (HP) and cortex, produced abundant interferon (IFN)-γ, activated glial cells, and drove neurodegeneration ^13^. Second, punctual depletion of Foxp3^+^CD4^+^ regulatory T (Treg) cells in the meninges of standard C57BL/6 (B6) mice unleashed local IFN-γ–producing lymphocytes, unlocking access of CD8^+^ T cells to the brain parenchyma, again confined to the HP and cortex, where they activated glial cells and promoted the death of radial glia-like (RGL) cells, thereby durably compromising neurogenesis ^27^. In both settings, impairment of T cells or blockade of IFN-γ was protective, strongly reducing neurodegeneration in the former case and rescuing RGL-cell death in the latter. Thus, we hypothesized that a deficit in Treg-cell numbers and/or function might underlie the CD8^+^-T-cell–mediated, IFNγ-driven neuropathology in the P301S tau transgenic mice, a mouse model of tauopathy and potentially in human tauopathy patients. The results described herein argue the verity of this hypothesis.

## RESULTS

### Male TE4 mice have a reduced representation of meningeal Treg cells at the symptomatic stage

The meninges are a three-layered membranous structure that encases the brain and spinal cord. They monitor brain health via CSF efflux and are in direct communication with the classical peripheral immune system ^28–32^. These inputs are integrated by a rich constellation of immunocytes in the dural layer (herein referred to as the meninges). Their remit extends well beyond surveillance for pathogens, supporting neuronal functions through tonic cytokine production ^33–38^, contributing to the clearance of brain-derived waste ^12,31,32^, and restraining local effector responses directed at the central nervous system (CNS) ^27,39^. In particular, we recently reported that meningeal Foxp3^+^CD4^+^ Treg cells are critical regulators of brain homeostasis ^27^. Hence, we initiated our exploration of the immunological antecedents of tauopathy by analyzing key disease stages. We comprehensively immuno-profiled the dura mater of male P301S tau transgenic mice expressing human APOE4 (TE4) ^13^ at three stages of disease: pre-symptomatic [2-4 months (m) of age], prodromal (5-6m, when tau deposition begins in the absence of degeneration), and symptomatic (9-11m, when cognitive deficits and brain atrophy are apparent) (Figure 1A). Littermate *APOE4* knock-in mice lacking the P301S tau transgene (E4) served as controls as APOE4 alone alters glial-cell activation and the inflammatory tone relative to standard B6 mice ^40^. Brain and spleen were analyzed in parallel so that any meningeal changes could be placed in both local and systemic contexts.

**Figure 1.**
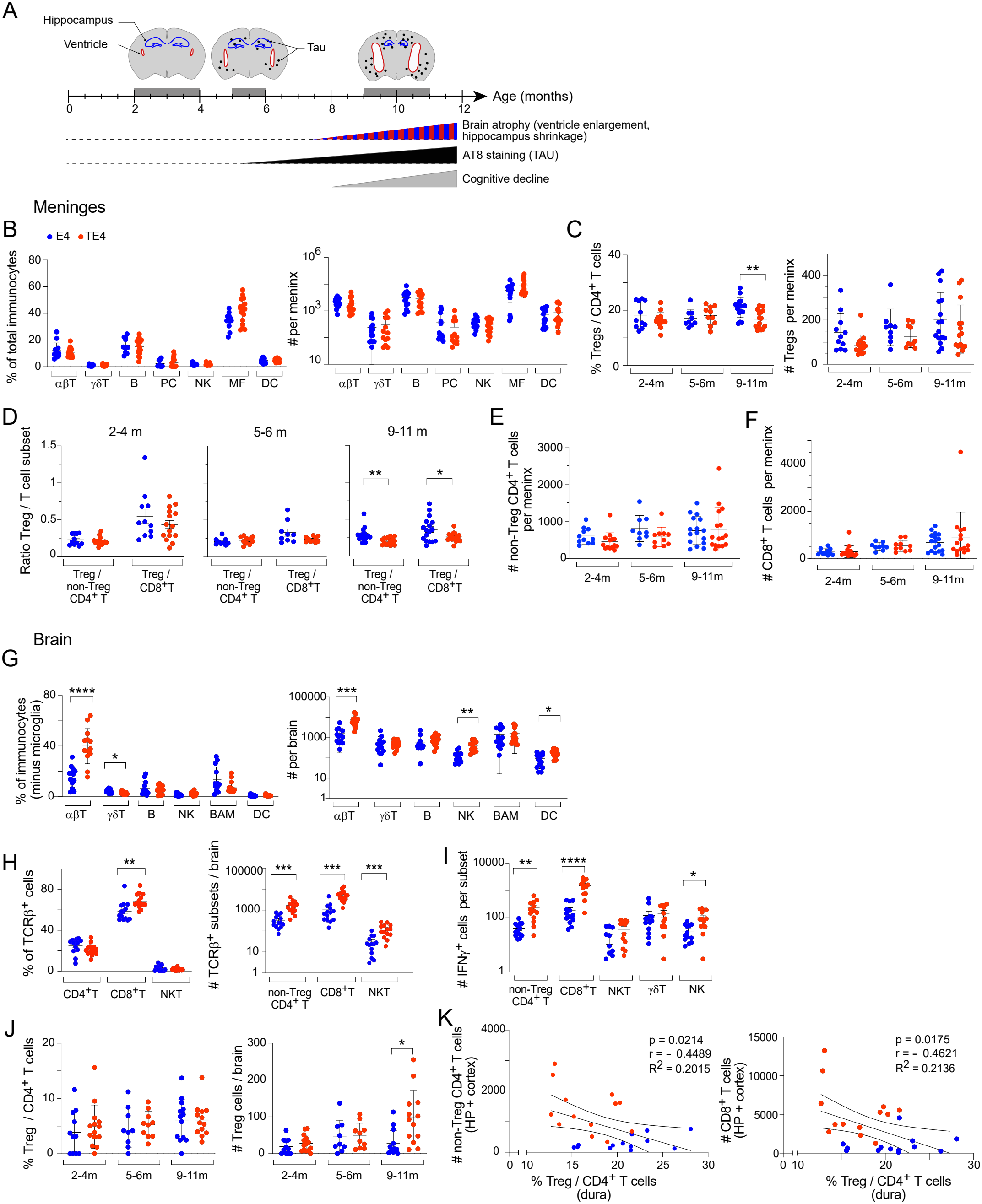
Meningeal Treg representation declines as brain T cells accumulate in male TE4 mice. (A) Schematic of the TE4 disease course. Grey bars indicate the pre-symptomatic (2-4 months), prodromal (5-6 months) and symptomatic (9-11 months) windows analyzed. (B-K) Flow cytometry of male E4 (blue) and TE4 (red) meninges (B–F) and brain (G–J). (B) Percentage (left) and counts (right) of select immunocyte populations. (C) Treg frequencies among CD4⁺ T cells (left) and counts (right) across timepoints. (D) Meningeal Treg:non-Treg CD4⁺ T and Treg:CD8⁺ T ratios. (E) Counts of non-Treg CD4⁺ T cells. (F) Counts of CD8⁺ T cells. (G) Percentage (left) and counts (right) of select immunocyte populations. (H) Percentage (left) and counts (right) of the major T cell subsets. (I) Counts of major IFN-γ⁺ cell subsets. (J) Treg frequencies among CD4⁺ T cells (left) and counts (right) across timepoints. (K) Correlations between dural Treg frequencies and non-Treg CD4⁺ T (left) or CD8⁺ T (right) counts in hippocampus (HP) plus cortex. Linear fits with 95% confidence bands. PC, plasma cells; MF, macrophages; BAM, border-associated macrophages; DC, dendritic cells; NK, natural killer cells; NKT, natural killer T cells; HP, hippocampus. Dots, individual mice; mean ± SD; n ≥ 15, pooled from ≥3 independent experiments. Unpaired Student’s t test (B–J); two-tailed Pearson correlation (K). *p < 0.05, **p < 0.01, ***p < 0.001, ****p < 0.0001.

In general, neither the innate nor the adaptive immunocyte populations of male TE4 (vs E4) meninges changed significantly as disease progressed (Figure 1B, Figure S1A-I). A rare exception was the Treg compartment: at the symptomatic stage, the fraction of CD4^+^ T cells that were Foxp3^+^ was significantly lower in 9-11m-old TE4 than E4 mice (Figure 1C, left). Although, given substantial data scatter, the decrease in Treg-cell numbers per meninx in TE4 mice did not reach significance (Figure 1C, right), the functionally determinant ratios of Treg cells to both non-Treg CD4+ and CD8+ T cells was clearly reduced at the symptomatic stage, and only then (Figure 1D), suggesting a relaxation of local regulatory constraint. These differences reflected a genuine Treg-cell defect as the numbers per meninx of non-Treg CD4^+^ and CD8^+^ T cells did not change significantly (Figure 1E, F). The subtypes of meningeal Treg cells did not change with either disease state or genotype (Figure S1J), remaining dominated by T-bet+ cells specialized in controlling type-I immune responses.

The reduced representation of Treg cells in the meninges of symptomatic male TE4 mice coincided with an accumulation of T cells in the brain parenchyma. At the 9-11m timepoint only, αβT cells were augmented in TE4 (vs E4) mice, both as a fraction of total immunocytes and in absolute numbers (Figure 1G, Figure S1K-Q). As previously reported ^13^, CD8+ T cells were especially increased (Figure 1H), as were IFN-γ–producing CD4^+^ T, CD8^+^ T and natural killer (NK) cells (Figure 1I). Brain Treg-cell numbers also rose at the symptomatic stage, but their representation among CD4+ T cells did not (Figure 1J), indicating that the regulatory compartment expanded only in proportion to the overall T-cell increase and not with the disproportionate gain in their number and frequency that typically accompanies the resolution phase of an inflammatory response ^41–43^. Importantly, there was a significant correlation between the fraction of Treg cells in the meninges and the numbers of non-Treg CD4^+^ and CD8+ T cells in the HP plus cortex (HP+C) (Figure 1K). No substantial differences between the splenic immunological profiles of TE4 and E4 mice were detected at any disease stage (Figure S1R-U).

Thus, tau-driven neurodegeneration is accompanied by a decrease in the representation of meningeal Treg cells. At the symptomatic stage of disease, the most striking immunological difference between the meninges of male TE4 and E4 mice is the decreased Treg:Teff cell ratio. There is also an unleashing of T and NK effector cells in the brain parenchyma at this disease stage, particularly those producing IFN-γ.

### The meninges and brain of symptomatic male TE4 mice are dominated by a convergent IFN response

To more broadly catalogue tissue changes in the tauopathy model, we performed whole-tissue RNA sequencing (RNA-seq) on meninges and HP+C samples from the same male symptomatic TE4 (vs E4) mice at the prodromal (5-6m) and symptomatic (9-11m) stages. At the symptomatic stage, 148 transcripts were more and 77 were less expressed in TE4 than in E4 meninges (FC≥2, FDR< 0.05) (Figure 2A). The enriched transcripts primarily encoded molecules involved in IFN responses (e.g. *Irf7, Gbp2b*) and extracellular-matrix organization (e.g. *Sparc, Col1a1, Thbs1, Adamts7*); while the impoverished transcripts included by those specifying neuronal proteins (e.g. *Nav3, Nr4a2, Rgs4, Syn2, Ngfr*). Gene-set enrichment analysis (GSEA) highlighted the increase in IFN response and extracellular-matrix–organization pathways in TE4 (vs E4) mice, along with decreased oxidative-phosphorylation and respiratory electron-transport–pathways (Figure 2B). In general, the transcript changes in the meninges of male TE4 mice were highly reminiscent of those in the meninges of standard B6 mice acutely depleted of Treg cells ^27^.

**Figure 2.**
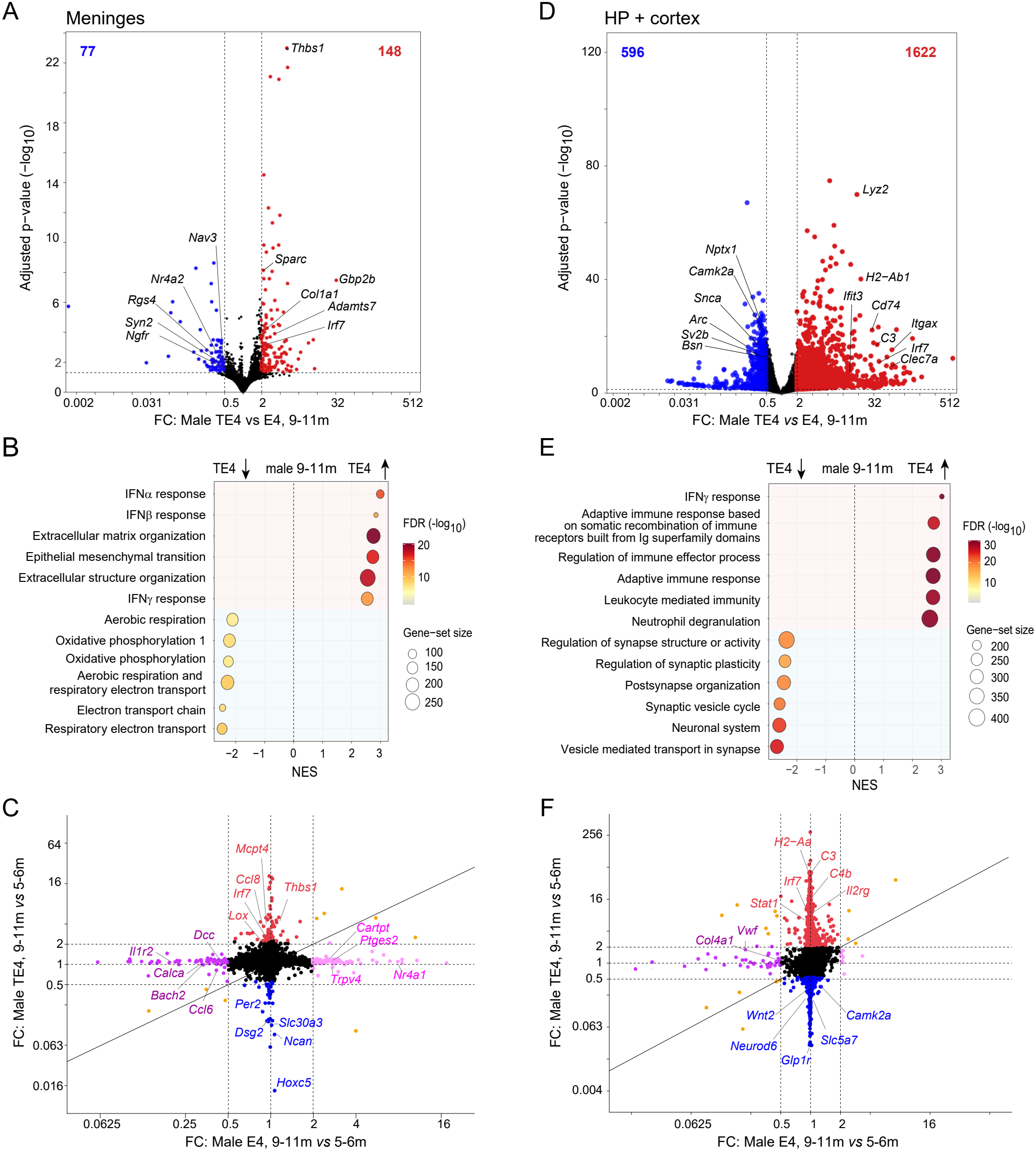
Tauopathy drives an interferon-dominated transcriptional shift in the meninges and the brain of male TE4 mice. (A-F) Whole-tissue RNA-seq of male E4 and TE4 meninges (A–C) and HP plus cortex (HP+C) (D–F). **(A)** Volcano plot of TE4 versus E4 at 9–11 months. **(B)** Gene-sets enrichment analysis of (A). Positive NES indicate enrichment in TE4 and negative NES impoverished in TE4. Dot size denotes gene-set size, color FDR. **(C)** FC/FC comparison of age-associated changes (9–11 versus 5–6 months) in TE4 (y-axis) and E4 (x-axis). Changes exceeding twofold restricted to TE4: red, up; blue, down; to E4: pink, up; purple, down; shared changes, gold. **(D-F)** As in (A-C), for HP + cortex. FC: fold change; FDR, False discovery rate; NES, Normalized Enrichment Score; DEG, differentially expressed genes. Samples: n = 3/genotype at 5–6 months; E4, n = 3 and TE4, n = 2 at 9–11 months. DEGs (A, D): adjusted p < 0.05 and FC > 2 or < 0.5; pathways (B, E): FDR < 0.05.

As aging can raise the inflammatory tone of multiple tissues in and of itself (termed inflammaging) ^44^, we asked whether the meningeal transcript changes in symptomatic male TE4 mice were related to aging, tauopathy or both. The fold-change:fold-change (FC:FC) plot of Figure 2C indicates that few of the age-associated gene-expression changes in the two genotypes were shared (i.e. the values fell close to a diagonal); rather, by far most of the changes were characteristic of one genotype or the other (i.e. the values fell along one of the axes). Transcripts enriched with age selectively in TE4 meninges (red dots, n = 57) included those encoding chemokines (e.g. *Ccl8*), mast cell proteins (e.g. *Mcpt4*), extra-cellular matrix components (e.g. *Lox, Thbs1*); and IFN-response proteins (e.g. *Irf7*); while those impoverished selectively in TE4 meninges (blue, n = 35) encompassed members of positional-identity (e.g. *Hoxc5*, *Dsg2*), circadian-rhythm (e.g. *Per2*) and neuronal (e.g. *Slc30a3, Ncan*) pathways. Substantially more transcripts changed with age selectively in E4 mice: up-regulation of transcripts (pink dots, n = 111) primarily related to neuropeptide, stromal and repair pathways (e.g. *Cartpt, Trpv4, Nr4a1, Ptges2*) and down-regulation of those (purple dots, n = 67) characteristic of immunological restraint (e.g. *Bach2, Il1r2*), myeloid-cell chemotaxis (e.g. *Ccl6*) and neuroimmune communication (e.g. *Calca, Dcc*) pathways.

The transcriptional profiles of the HP+C samples from symptomatic male TE4 and same-aged E4 mice diverged much more than their meninges profiles did: 1622 transcripts significantly (FC≥2; FDR<0.05) enriched and 596 impoverished in the HP+C tissues from 9-11m-old TE4 mice (Figure 2D). Up-regulated genes included those associated with IFN-signaling (e.g. *Irf7, Ifit3*), antigen-presentation (e.g. *Cd74, H2-Ab1*), disease-associated–microglia (e.g. *Clec7a, Itgax*) and glial-cell–activation (e.g. *Lyz2, C3*) pathways; while down-regulated genes were dominated by those encoding synaptic and neuronal proteins (e.g. *Bsn, Sv2b, Nptx1, Arc, Camk2a, Snca*). GSEA highlighted increases in IFN-γ–response and adaptive-immunocyte--related pathways and decreases in synaptic-organization and vesicle-cycling pathways in HP+C tissues from TE4 (vs E4) mice (Figure 2E).

Again, few of the age-associated transcriptional changes in the HP+C samples were shared between males of the two mouse genotypes (Figure 2F). IFN-signaling (e.g. *Irf7, Stat1*), immune-activation (e.g. *H2-Aa, Il2rg*) and complement (e.g. *C3, C4b*) pathways were enriched with age selectively in TE4 HP+C tissues (red dots, n = 1393); while synaptic-transmission (e.g. *Slc5a7, Camk2a*), neuroprotection (e.g. *Glp1r*) and neurogenesis (e.g. *Neurod6, Wnt2*) pathways were impoverished (blue dots, n = 592). Aging of E4 mice changed HP+C expression of very few transcripts (purple dots, n=37; pink dots =10), primarily down-regulation of those encoding vascular or basement-membrane proteins (e.g. *Vwf, Col4a1*) (purple dots).

In brief, two major additional points emerge from the whole-tissue transcriptomic analyses. First, the meninges and HP+C tissues of mice with tauopathy are dominated by a convergent IFN-response program, together with congruous reductions in neuronal and synaptic programs, indicating that the pathological meninges and HP+C responses are coordinated rather than independent. Increases in extracellular-matrix–remodeling pathways and compromised oxidative-phosphorylation and electron-transport programs remain confined to the meninges. Second, in neither compartment does aberrant Tau expression simply exacerbate the aging program of E4 mice; rather Tau aggregation and neurodegeneration engages a largely separate set of genes, above all IFN-response genes.

### Female TE4 mice, which develop less severe tauopathy and neurodegeneration than age-matched males, have an enhanced meningeal Treg-cell representation

The basal immunological tone differs between males and females, as does their susceptibility to many autoimmune, neurodegenerative and malignant diseases ^45,46^. Most relevant here, females develop AD more frequently than males do, while the opposite is true of patients with primary tauopathies ^47–50^. Not surprisingly, then, female TE4 mice have a delayed and attenuated disease compared with that of same-aged, losing less weight and remaining more cognitive healthy. We wondered whether 9-11m-old female TE4 mice showed the same paucity of meningeal Treg cells that symptomatic TE4 males did. Thus we compared the immunological, transcriptional and neuropathological profiles of the two sexes at the pre-symptomatic, prodromal and symptomatic stages, as defined above.

When compared head-to-head, the meningeal immunocyte profiles of male and female TE4 (vs E4) mice were indistinguishable at 2-4m and 5-6m of age (Figure S2A-K), significantly diverging at only 9-11m (Figure 3A). While the meninges of symptomatic male TE4 mice showed a reduction in Treg cells, female meninges showed an augmentation in their frequency at the same age. Male TE4 mice had significantly reduced Treg frequencies and numbers compared to females, whereas male and female E4 controls did not manifest an analogous difference. The functionally determinant Treg:Teff-cell ratios were also higher in the latter case (Figure 3B, Figure S3A), suggesting that the sex-divergent Treg-cell representations had functional relevance. Immunocyte composition and numbers did not significantly differ in the brains of the two sexes at any disease stage (Figure S2L-V) except that HP+C tissue from female TE4 mice harbored a larger fraction of PD-1^+^TOX^+^CD8^+^ T cells than did their E4 counterparts at 9-11m (Figure S3B), potentially of importance because this CD8^+^ subtype includes so-called exhausted T cells with reduced functional capabilities ^51–53^. No significant differences were observed in spleens of the two sexes at any disease stage (Figure S2W-Y).

**Figure 3.**
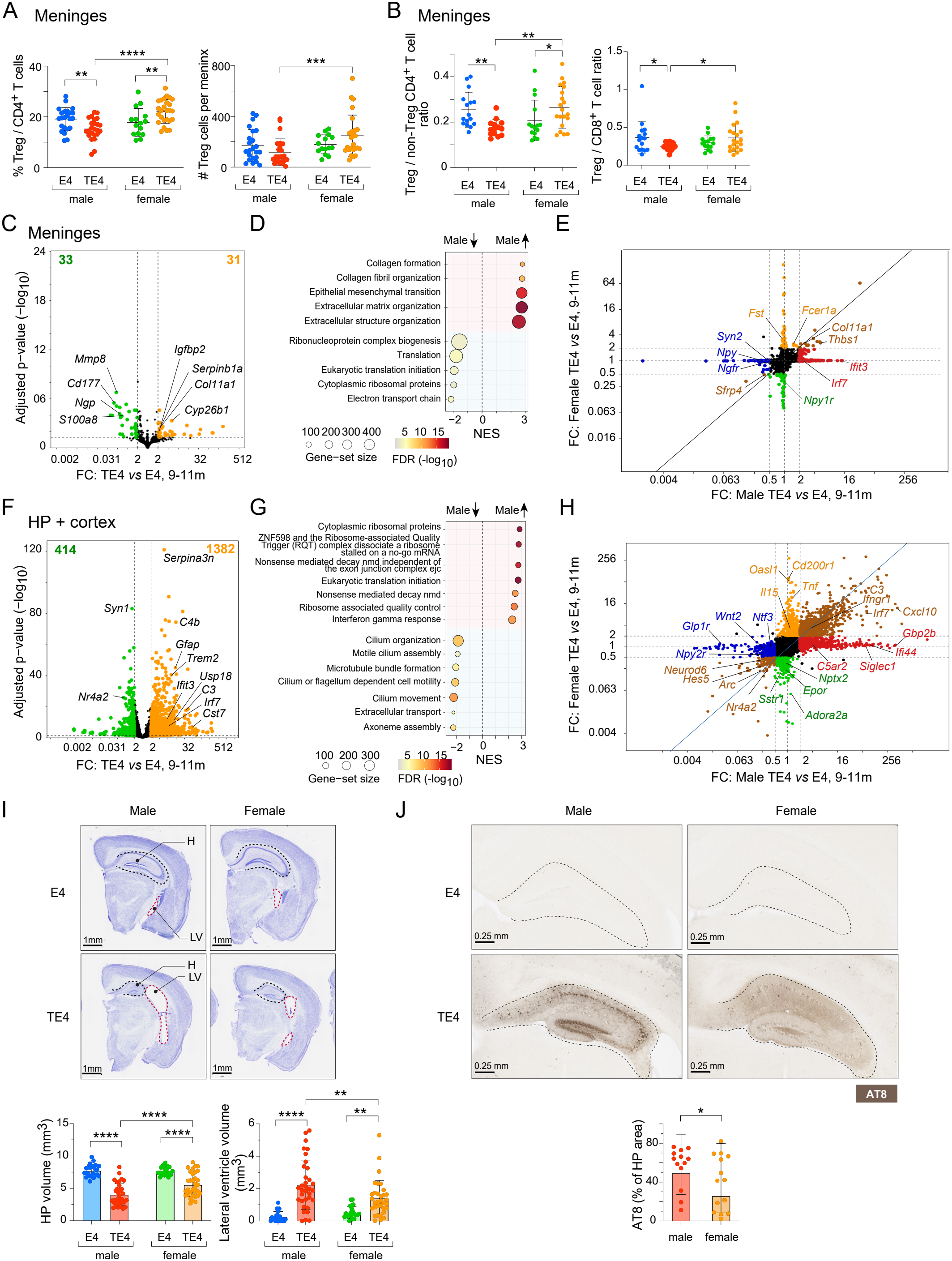
Sex-dependent meningeal Treg responses accompany distinct tauopathy phenotypes. E4: males, blue; females, green. TE4: males, red; females, orange. Mice were analyzed at 9–11 months in experiments including both sexes; male data in (A, B) are reused from Figure 1 (A) Percentage (left) and counts (right) of meningeal Treg cells. (A) Meningeal Treg frequencies (left) and counts (right). (B) Treg:non-Treg CD4⁺ T (left) and Treg:CD8⁺ T (right) ratios. (C-H) Whole-tissue RNA-seq of meninges (C-E) and HP+C (F-H). (C) Volcano plot of female TE4 vs E4 mice. Down- (green) and up-regulated (orange) DEG are indicated. (D Gene-set enrichment in male versus female TE4 mice. Dot size, gene-set size; color, −log₁₀ FDR. (E) TE4-versus-E4 FC/FC comparisons in males (x-axis) and females (y-axis). Changes exceeding twofold in males only: red, up; blue, down; females only: orange, up; green, down; both sexes, brown. (F-H) As in (C-E) for HP+C. (I) Representative Nissl-stained sections (top), outlining HP (black) and lateral ventricle (LV, red), and corresponding volumes (bottom, left/right). Scale bars, 1 mm. (J) Representative hippocampal AT8 staining (top) and AT8⁺ area in TE4 mice (bottom). Scale bars, 0.25 mm. LV, lateral ventricle; RNA-seq thresholds and abbreviations as in Figure 2. Dots, individual mice (A, B, I, J); mean ± SD; n ≥ 15, pooled from ≥3 independent experiments. Two-way ANOVA (A, B, I); unpaired Student’s t test (J). Significance symbols as in Figure 1.

In the same whole-tissue RNA-seq experiment as that illustrated in Figure 2, we also sequenced meninges and brain tissue from females of the same age. The transcript profile of the meninges from 9-11m–old female TE4 mice differed from that of E4 females (FC>2, FDR<0.5) less than the profiles of their male counterparts diverged from each other: 31 up- and 33 down-regulated transcripts versus 148 and 77 (Figure 3C vs Figure 2A). The female TE4(vs E4)-enriched transcripts were associated with pathways related to stromal-cell regulation (e.g. *Igfbp2, Cyp26b1*) and extracellular-matrix turnover (e.g. *Col11a1, Serpinb1a*); while the impoverished transcripts were related to neutrophil and other innate-immunocyte programs (e.g. *Cd177, Mmp8*) or to antimicrobial-peptide programs (e.g. *Ngp, S100a8*). In a comparison of the two sexes, GSEA highlighted increases in collagen-formation and matrix-organization pathways along with decreases in metabolic and translational programs in male TE4 meninges at the symptomatic stage (Figure 3D). According to the FC:FC plot of Figure 3E, a substantial fraction of the transcripts significantly changed in the meninges of 9-11m–old TE4 (vs E4) mice were shared between the two sexes (brown dots), notably up-regulation of those encoding extracellular-matrix–remodeling proteins (e.g. *Col11a1*, *Thbs1*) and down-regulation of those specifying inhibitors of Wnt signaling (*Sfrp4*). However, many transcript changes were skewed towards one sex or the other (red or orange dots), including enrichment of IFN pathways (e.g. *Irf7, Ifit3*) in males and of innate-immune regulation and tissue-remodeling programs (e.g. *Fcer1a, Fst*) in females. The two sexes down-regulated expression of different neurotrophic and neuropeptide signaling genes (e.g. *Syn2*, *Ngfr2*, *Npy*, *Npy1r*). Despite these differences, volcano plots indicate that the expression of genes significantly up- or down-regulated in the meninges of symptomatic TE4 (vs E4) males generally changed in the same direction in of aged-matched female TE4 meninges (Figure S3C, D), suggesting that the female response was a muted version of that made by males rather than a distinct program.

The picture in the brain parenchyma was qualitatively similar to but quantitatively more exaggerated than that in the meninges. Like HP+C tissue from symptomatic male TE4 (vs E4) mice, that of females was enriched in transcripts associated with an IFN response (e.g. *Ifit3, Irf7, Serpina3n*) as well as those encoding complement (e.g. *C3, C4b*) and gliosis (e.g. *Gfap, Trem2, Cst7*) proteins; and was impoverished in transcripts reflective of neuronal signaling and synaptic processes (e.g. *Syn1, Nr4a2*) (Figure 3F, G). Nonetheless, the FC:FC plot of Figure 3H revealed most of the brain response to be shared between the two sexes (brown dots), although the slight off-diagonals indicate some male bias in the degree of shared-gene up-regulation and female bias in the degree of shared-gene down-regulation. Like what we had observed in the meninges (Figure S3C, D), the sets of genes differentially expressed by 9-11m male TE4 vs E4 HP+C samples were analogously up- or down-regulated in the equivalent female comparisons (Figure S3E, F).

The parallel directions but differing degrees of the transcriptional changes in 9-11m–old male and female TE4 (vs E4) HP+C tissues were reflected in their profiles of neurodegeneration. Both sexes showed hippocampal atrophy and ventricular enlargement at this age, but they were significantly more severe in males (Figure 3I), which also showed a greater AT8^+^ tau deposition in the hippocampus than females did (Figure 3J).

Thus, female TE4 mice mount immunological, transcriptional and neurological responses to aberrant tau deposition that are generally similar to those of males but are somehow dampened. A striking difference, however, is the representation of meningeal Treg cells in the two sexes: reduced in males but enhanced in females.

### Local depletion of activated (CD25^+^) meningeal Treg cells accelerates the inflammatory cascade in female TE4 mice

As discussed just above, female TE4 mice appeared to be at an earlier disease stage than that of their male counterparts, which suggested a test of the functional relevance of Treg cells in this tauopathy model. Should Treg cells be a critical disease-restraining element, reducing them in TE4 females should render their neuroinflammatory and neuropathology indices more like those of age-matched males. To deplete Treg cells locally and for a prolonged duration, we employed osmotic pumps to deliver anti-CD25 monoclonal antibodies (mAbs) (clone PC61) continuously into the lateral ventricle for two months – from the prodromal stage (7.5m) to the age at which males, but not females, show substantial neurodegeneration (9.5m) (Figure 4A). Control IgG was administered to TE4 mice in parallel; and additional controls were E4 mice treated with anti-CD25 mAb or irrelevant IgG. According to this procedure, the mAbs would first reach the meninges via CSF efflux ^54–56^ and their low concentration would not be sufficient to exert a systemic effect. Meninges, HP+C, and spleen samples were harvested at 9.5m for flow-cytometric, immunohistological and neuropathological analyses. Anti-CD25 mAb is a well-established means of depleting the pool of activated Treg cells, whether systemically^41,57,58^ or specifically in the meninges ^27^. The total number of Treg cells is not usually reduced by such treatment as resting Treg cells proliferate in response to the ensuing inflammation and are quickly ablated once they up-regulate CD25 expression [e.g. ^41^].

**Figure 4.**
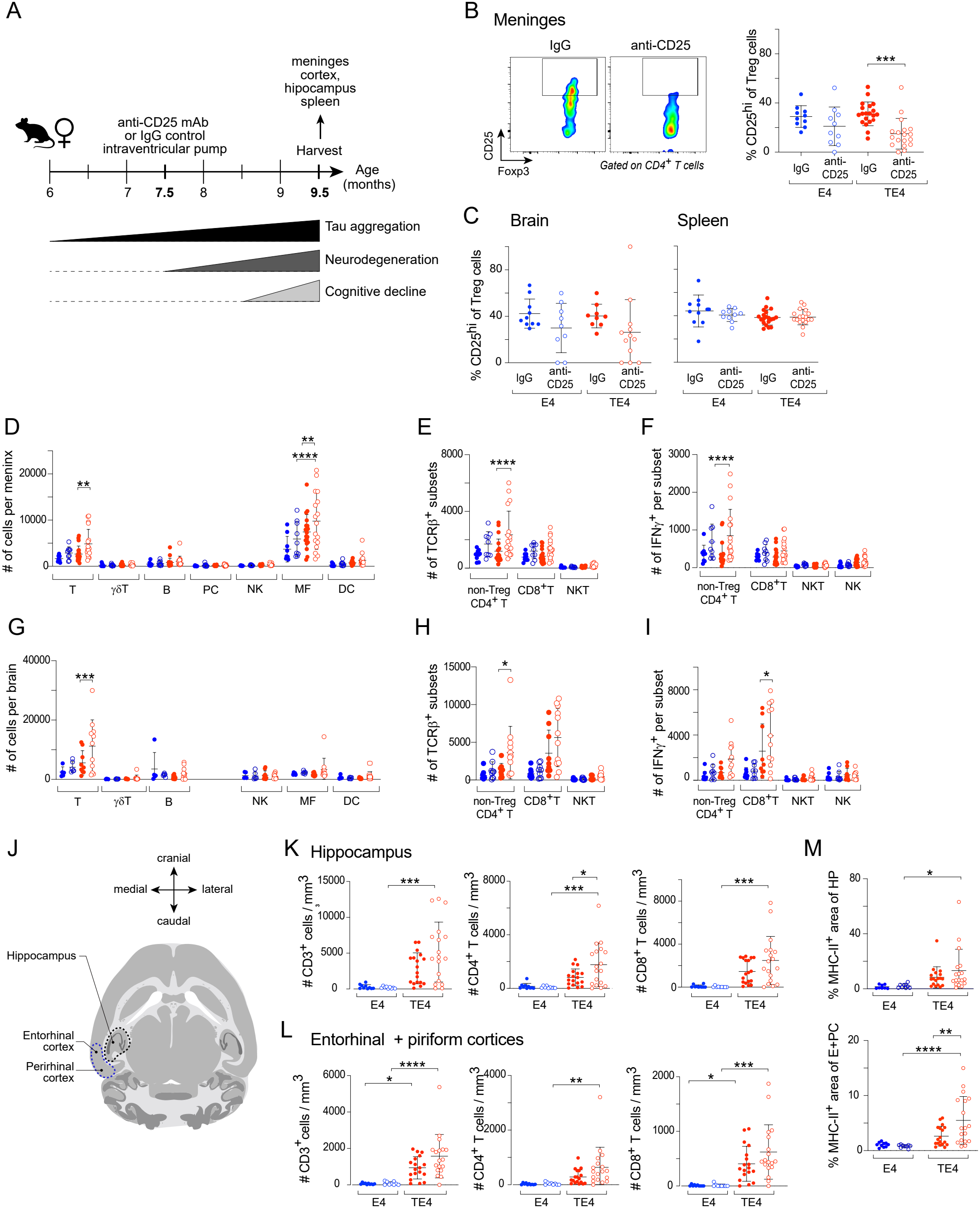
Partial meningeal Treg depletion increases T cell infiltration in the TE4 brain. (A) Female E4 (blue) and TE4 (red) mice received intraventricular anti-CD25 mAb (open symbols) or control IgG (filled symbols) by osmotic pump from 7.5–9.5 months; meninges, HP+C, and spleen were collected at 9.5 months. (B) Representative meningeal CD25^hi^ gating (left) and frequencies among Tregs in meninges (C). (C) Frequency of CD25^hi^ Treg cells in brain (left) and spleen (right). (D) Counts of select meningeal immunocyte populations. (E) Counts of the major meningeal T cell subsets. (F) Counts of the major meningeal IFN-γ⁺ cell subsets. (G-I) As in (D-F) per brain. (J) Schematic of the regions quantified by confocal microscopy in (K-M). (K) Densities of CD3⁺ (left), CD4⁺ (center) and CD8⁺ (right) T cells in the HP. (L) As in (K) for the EP+C. (M) MHC-II⁺ area of the HP (top) and of the E+PC (bottom). EP+C, entorhinal plus piriform cortices. Dots, individual mice; mean ± SD; n ≥ 9, pooled from ≥12 independent experiments. Two-way ANOVA (B-I, K-L). Significance symbols as in Figure 1.

Our delivery of anti-CD25 mAb to female TE4 mice was both local and effective. The fraction of CD25^+^ Treg cells [stained with a non-competing anti-CD25 clone, QA19A49 ^27^] was reduced in the meninges of 9.5m-old female TE4 mice (Figure 4B). No significant changes were observed in the brain or spleen (Figure 4C), arguing for limited if any passage of the mAbs across the brain ependyma and its systemic leakage. As expected, the frequency of total Treg cells remained unchanged in the females administered anti-CD25 mAb, while their numbers rose in parallel with the increase in αβT-cell numbers (Figure S4A). The distribution of the major subtypes of meningeal-Treg cells also did not change (Figure S4B). Loss of the activated-Treg pool resulted in expansion of the meningeal αβT-cell compartment both in numbers and frequency (Figure 4D, Figure S4C, D). Non-Treg CD4^+^ T cells increased the most (Figure 4E, Figure S4E), especially those producing IFN-γ (Figure 4F).

An increase in αβT-cell numbers was the major change in the brain (Figure 4G, Figure S4F, G): an augmentation of non-Treg CD4^+^ T cell numbers with a smaller increase in CD8^+^ T cells (Figure 4H, Figure S4H); along with a boost in IFN-γ–producing CD8^+^ T cells (Figure 4I), the population reported to be the principal neurotoxic effector in tauopathy ^13,14^. No relevant changes in the spleen were observed after the anti-CD25 mAb treatment (Figure S4I-L).

We then asked precisely where in the brain the inflammatory infiltrate was located. The HP is a known hotspot for T cell accumulation in symptomatic male TE4 mice ^13^, as well as after punctual Treg-cell depletion in the meninges of standard B6 mice ^27^. In individuals with AD, the entorhinal cortex is the site where tau deposition begins^59–64^ and it is a point of connection between the HP and the rest of the cortex ^64–66^, rendering the entorhinal and piriform (EP) cortices the cortical regions of primary interest (Figure 4J). Immunostaining revealed CD3^+^ T cells to increase in the HP of female TE4 mice treated with anti-CD25 mAb, driven largely by more CD4^+^ T cells; there was also a smaller non-significant gain in CD8^+^ T cells (Figure 4K, Figure S5A). For both T-cell subsets, the values for TE4 mice administered anti-CD25 mAb were significantly different from those of analogously treated E4 controls, while IgG-treated TE4 and E4 mice did not differ. Immunostaining of the EP cortices showed a very similar pattern (Figure 4L, Figure S5B): an augmentation of CD3^+^ and CD4^+^ T cells, and CD8^+^ T cells that fell just short of significance. Thus, T cells accumulated in the regions both where tau is deposited and neuroinflammation is concentrated, a boost driven primarily by non-Treg CD4^+^ T cells at both sites and accompanied by a consistent, though weaker, CD8^+^ T cell increase.

In contrast, immunohistology revealed microglial changes that were primarily a response to genotype rather than treatment differences. The area of Iba1^+^ cells increased and that of P2ry12^+^ cells decreased in the HP and EP cortices of 9.5m-old female TE4 mice irrespective of the Ab administered (Figure S5C, D). Astrocytes (GFAP^+^) showed a similar pattern of response (Figure S5E). However, the area of MHC-II^+^ cells behaved differently: significantly higher in the HP of TE4 females administered anti-CD25 than in their E4 counterparts, and exceeding the areas of both anti-CD25-treated E4 mice and IgG-treated TE4 mice in the EP cortices (Figure 4M). As MHC-II molecules are IFN-γ–inducible, it was not surprising to find that their increase was confined to those brain regions where IFN-γ–producing T cells accumulated, marking them as hubs of local antigen presentation rather than of generalized glial-cell activation [which is already enhanced in TE4 (vs E4) mice].

In brief, then, two months of anti-CD25 delivery to CSF of TE4 females was sufficient to allow their disease to “catch up with that of untreated males at 9.5m of age. Mechanistically, the anti-CD25–treated females showed depletion of the pool of activated meningeal Treg cells, unleashing of the dural CD4^+^ T cells that produce IFN-γ, and invasion of the EP cortices and the HP by IFN-γ–producing T cells – the regions where neurodegeneration appears earliest and most severely in this model of tauopathy.

### Local depletion of activated Treg cells in the meninges also accelerates cortical neurodegeneration and hippocampal tau deposition

To determine whether the accelerated inflammatory cascade in the brains of female TE4 mice treated with anti-CD25 mAb translated to greater tissue damage, we performed a variety of neuropathological assays at the 9.5m timepoint, quantifying: volumes of the HP, EP cortex, and lateral ventricle (LV), thickness of the pyramidal layer (of the EP) and of the dentate gyrus (DG) granular-cell layer (of the HP), tau burden, and circulating levels of neurofilament light chain (NfL).

Damage to the HP was comparatively mild. The HP volume, DG granular-cell layer thickness, and lateral ventricle size were all significantly different in E4 and TE4 females, diverging to a greater degree in those treated with anti-CD25 than with control IgG; yet none of these parameters differed significantly between TE4 mice undergoing the two treatments (Figure 5A). Rather, the anti-CD25–induced damage occurred preferentially in the EP cortex of TE4 females, the regions subject to the most T-cell infiltration and greatest induction of MHC-II molecules (Figure 4L, M). Both the volume of the EP cortex and the thickness of the pyramidal layer were reduced in TE4 mice treated with anti-CD25 mAb compared with IgG-treated TE4 controls or with either of the E4 groups (Figure 5B). Tau deposition was also altered: the AT8^+^ area rose in the HP of anti-CD25–treated TE4 mice, while the EP cortex, already covered to roughly 40% in both TE4 groups, showed no further accumulation (Figure 5C).

**Figure 5.**
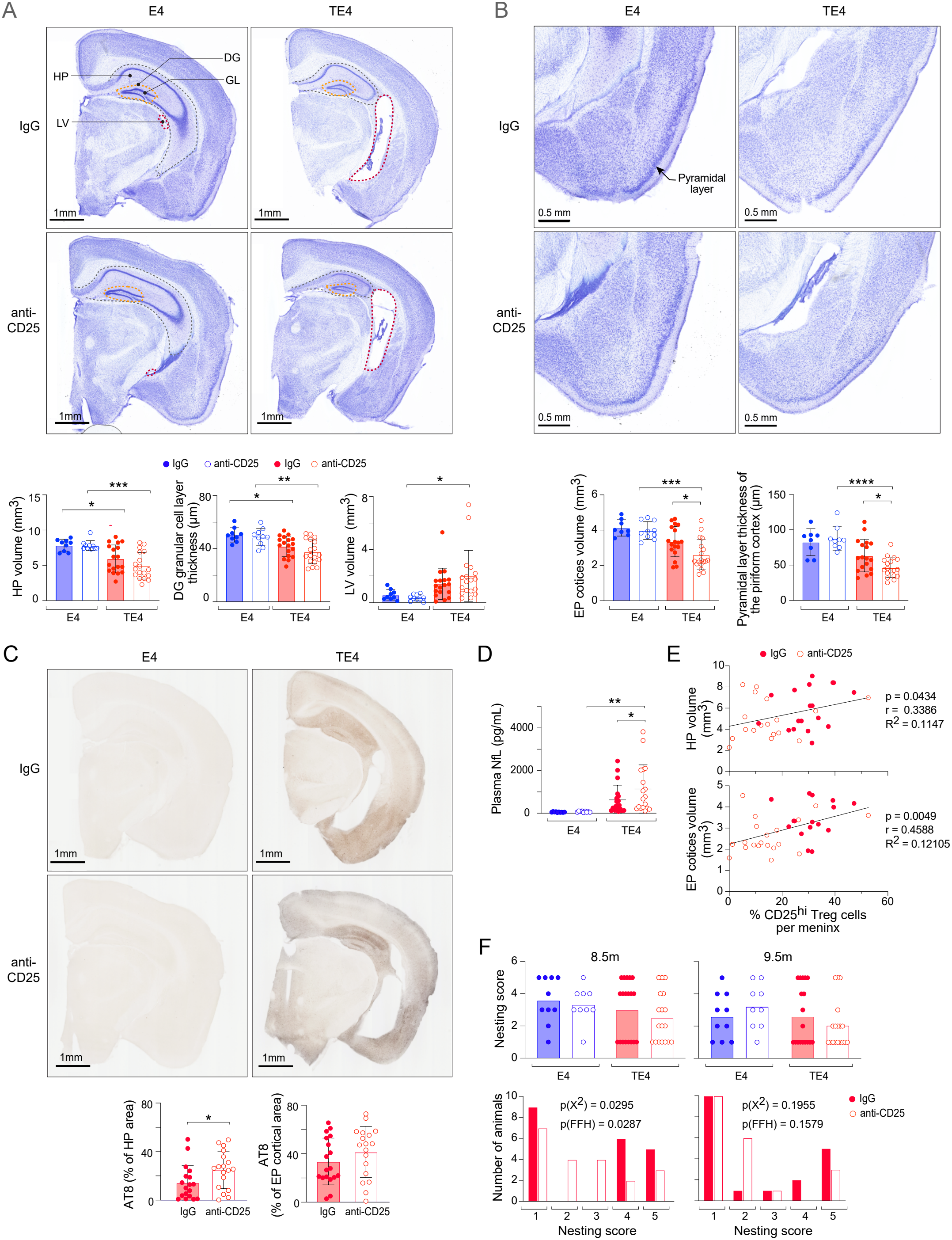
Partial meningeal Treg depletion aggravates neurodegeneration, tau pathology, and nesting deficits in female TE4 mice. Female E4 and TE4 mice treated as in Figure 4A; symbols as in Figure 4. (A) Representative Nissl-stained sections (top; outlines as in Figure 3I) and HP volume, dentate gyrus (DG) granule cell layer (GL) thickness, and LV volume (bottom, left to right). Scale bars, 1 mm. (B) Representative Nissl-stained E+PC sections (top; arrow, pyramidal layer) and cortical volume and piriform pyramidal layer thickness (bottom, left/right). Scale bars, 0.5 mm. (C) Representative AT8-stained sections (top) and quantification of AT8⁺ area (bottom) of TE4 group: HP (left) and E+PC (right). Scale bars, 1 mm. (D) Plasma NfL concentration. (E) Correlation between meningeal CD25^hi^ Treg frequencies with HP (top) and E+PC (bottom) volumes. Lines, linear fit. (F) Nesting scores at 8.5 and 9.5 months (top) and TE4 score distributions (bottom). DG, dentate gyrus; NfL, neurofilament light chain; FFH, Freeman-Halton exact test, other abbreviations as per Figure 3 and 4. Dots, individual mice; mean ± SD; n ≥ 9, pooled from ≥12 independent experiments. Two-way ANOVA (A, B, D), unpaired Student’s t test (C), two-tailed Pearson correlation (E), and χ² and Freeman-Halton exact test (F).

Neuropathological changes were also reflected in the blood: plasma NfL levels, a marker of neuroaxonal injury, were elevated in anti-CD25–treated TE4 mice relative to both IgG-treated TE4 controls and the two E4 groups (Figure 5D) confirming greater axonal injury in the anti-CD25 vs. IgG treated TE4 mice. Across individual animals, the HP and EP cortices values were significantly positively correlated with the frequency of CD25^+^ Treg cells in the meninges (Figure 5E) consistent with the depletion of these cells leading to greater tissue damage.

In general, the mAb-delivering cannula precluded our performing behavioral assays, but nest building could be meaningfully scored. Allowing for the effect of the surgery itself, (which likely accounts for the lower than usual scores of our E4 controls relative to published unoperated cohorts) ^13,14^ depletion of activated meningeal Treg cells resulted in poorer nesting scores at 8.5m, a difference no longer detectable a month later (Figure 5F).

Thus, sustained depletion of the activated Treg pool in the meninges of female TE4 mice produces a regionally patterned brain injury rather than a global one. Significant structural loss is confined to the EP cortex area, which mounts the strongest immune response in this context; while tau accumulation is primarily within the HP, a region that also host more immunocytes in mice impoverished in activated Treg cells. Indeed, the EP cortex and HP volume are significantly positively correlated with the size of the residual pool of activated meningeal Treg cells.

### Meningeal Treg cells in symptomatic TE4 males are deficient in IL-10 production, accompanied by a reduced IL-10 response in the *Cx3cr1^+^* subtype of CD8^+^ T cells

We asked whether the meningeal Treg cells in mice with tauopathy were compromised in function as well as representation. As a first look, we distilled out the Treg-cell components from published single-cell (sc)RNA-seq data on the dural CD45^+^ cells of 9.5m-old male TE4 and E4 mice ^13^ and compared their transcriptional profiles. Given the paucity of Treg cells recovered, we performed a pseudo-bulk analysis of the distilled data (FC ≤ 2, p ≤ 0.05) (Figure 6A). Among the transcripts differentially expressed by the two genotypes were two that encode Treg effector molecules known to be critical for tissue protection by Treg cells in diverse contexts: *Il10* and *Areg*, both less expressed in the meningeal Treg cells from TE4 mice. Treg production of IL-10 dampens autoimmunity and inflammation in a variety of settings, both in mice and humans ^67–69^, while Areg (amphiregulin) production usually promotes tissue regeneration – of damaged skeletal muscle or lung, for example ^41,70^.

**Figure 6.**
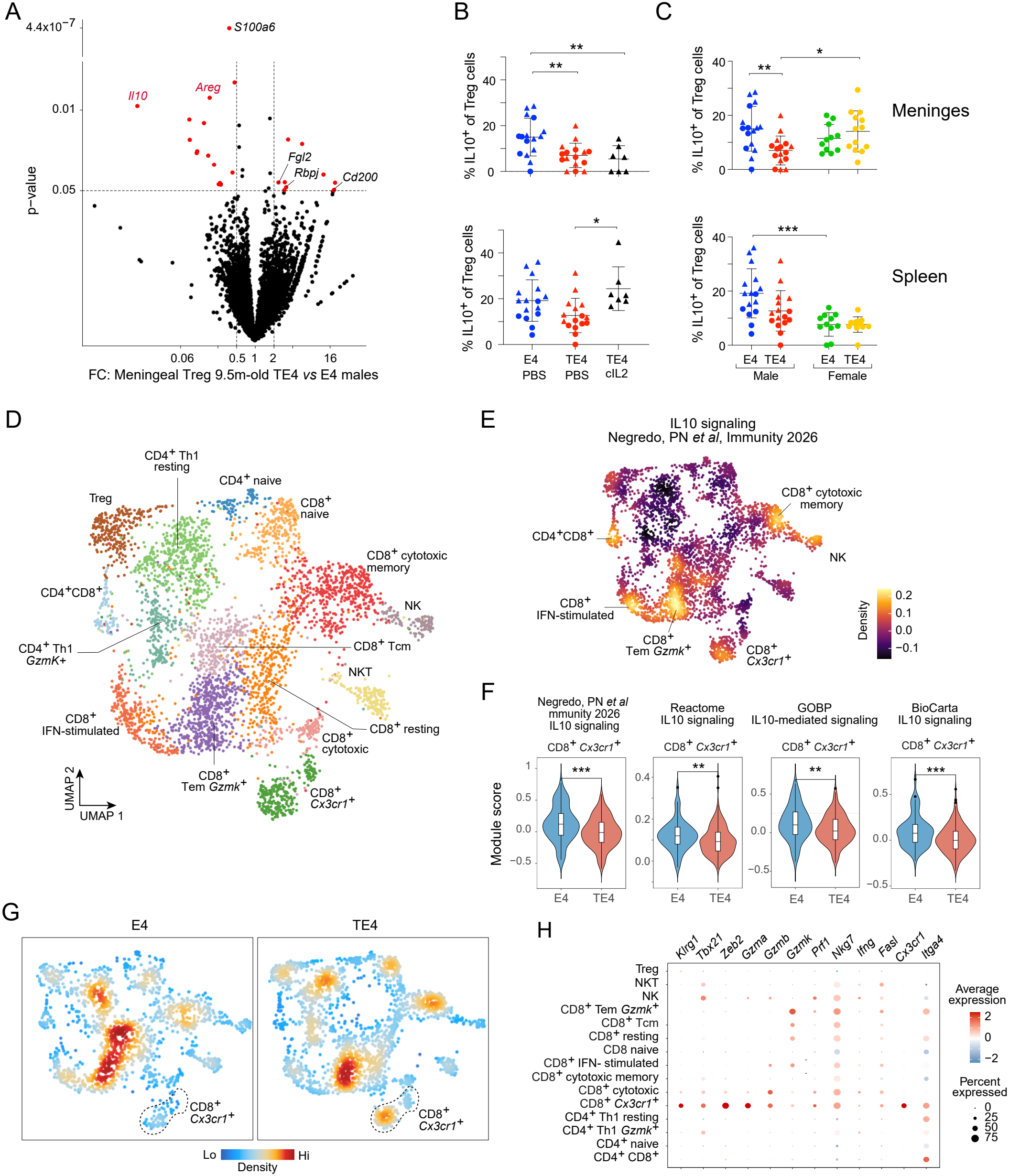
Male TE4 mice show reduced IL-10⁺ meningeal Treg frequencies and IL-10 signatures in CD8⁺ Cx3cr1⁺ T cells. (A, D-H) Reanalysis of meningeal scRNA-seq from 9.5-month-old male E4 and TE4 mice (ref. 13). (A) Treg pseudobulk volcano plot. Red, DEGs (p<0.05, FC>2 or <0.5). (B) Percentage of IL-10⁺ Treg cells in meninges (top) and spleen (bottom) of male E4 and TE4 mice. Symbol shapes denote mice i.p. treated with PBS/cIL2 (triangle) or untreated (circle). (C) Same as B but comparing male and females. Note male data is same as in (A). (D) UMAP representation annotated by cluster. (E) Density of the IL-10 signaling signature from ref. (70) projected onto the UMAP. (F) Module scores for four IL-10 signaling gene sets in CD8⁺ Cx3cr1⁺ cells of E4 versus TE4. (G) Normalized local cell densities in UMAP space from E4 or TE4. (H) Dot plot of selected cytotoxicity-associated genes by cluster. cIL2, IL-2:anti-IL-2 complexes; UMAP, Uniform Manifold Approximation and Projection; Tcm, central memory T cells; Tem, effector memory T cells; other abbreviations as per Figure 1. Each datapoint is from an individual mouse (B, C). Mean ± SD; n ≥ 7, pooled from ≥4 independent experiments. Significance symbols as in Figure 1. Two-way ANOVA [(B, C)], Wilcoxon test [(F)]. Summary plots show data pooled from ≥XXXX independent experiments.

To confirm that these transcriptional differences were reflected at the protein level, we evaluated Areg and IL-10 production by meningeal and splenic Treg cells after a brief stimulation (Figure 6B, Figure S6A). Flow-cytometric analysis revealed the fraction of Areg^+^ Treg cells to be unchanged in 9-11m-old T4 (vs E4) mice, in both the meninges and spleen of both males and females (Figure S6B, C). In contrast, the fraction of IL-10^+^ Treg cells fell by about half in the meninges of symptomatic TE4 males. Spleen values from the same mice were not significantly different between the two groups, arguing for a local constraint rather than a systemic property of TE4 Treg cells. Notably, the mean fluorescence intensity (MFI) of IL-10 staining within the IL-10+ Treg-cell fraction was comparable between the two genotypes in both organs (Figure S6D), indicating that TE4 mice harbor fewer IL-10–producing meningeal Treg cells rather than having Treg cells that produce less IL-10 on a per-cell basis. The Areg MFI within the Areg+ Treg population also did not change with genotype or organ (Figure S6E).

To determine whether the deficit in IL-10 production by meningeal Treg cells in symptomatic TE4 males could be corrected by expanding the meningeal Treg pool, we intraperitoneally injected complexes of IL-2 and the anti-IL-2 mAb clone, JE56, (cIL-2) into 7.5m-old TE4 males (Figure S6G). Such complexes are an established method for substantially expanding Treg populations, with their high-affinity IL-2 receptors, while minimally increasing other lymphocyte populations, which predominantly display medium and/or low-affinity IL-2 receptors ^71,72^. We recently successfully applied this approach to selective expansion of the meningeal Treg compartment of standard B6 mice ^27^. cIL-2 treatment did increase the fraction of IL-10-producing Treg cells in the spleen of symptomatic TE4 mice but left the meningeal fraction unchanged (Figure 6B), despite globally increasing the meningeal Treg population (Figure S6H). Nor did the globally expanded meningeal Treg compartment quench the local effector T cell responses: T cell numbers, subsets and IFN-γ^+^ fractions went unchanged in the meninges (Figure S6I-K) and brain (Figure S6L-O). In the spleen, the cIL-2–expanded Treg compartment was not accompanied by other changes in the lymphocyte profiles (Figure S6P-S).

An additional correlation between the frequency of IL-10^+^ meningeal Treg cells and their functional potential was found in a male:female comparison. At the symptomatic stage, TE4 males had a significantly lower fraction of IL-10-producers within their meningeal Treg compartment than did TE4 females of the same age and, unlike the case for males, female E4 and TE4 values were indistinguishable (Figure 6C). Again, the IL-10+ fraction of Treg cells showed the same IL-10 MFI (Figure S6F).

To identify the meningeal lymphocytes signaled by IL-10, we returned to the scRNA-seq dataset analyzed in Figure 6A. This time, we distilled out the meningeal T- and NK-cell data, combined the data from the meninges of TE4 and E4 mice, and re-clustered them, yielding fifteen annotated populations (Figure 6D, Figure S6T). Superimposing published IL-10–signaling signatures ^73^ revealed CD8^+^ T cells to be by far the most active responders to this cytokine (Figure 6E). Amongst the various CD8^+^ subtypes, that marked by *Cx3cr1* expression was the only one in which the strength of the IL-10 signature was dampened in symptomatic TE4 (vs E4) mice – with each of four signatures tested (Figure 6F). Comparing TE4 and E4 transcript-density plots indicated that the *Cx3cr1^+^* meningeal CD8^+^ T cell population was over-represented in TE4 males (Figure 6G), consistent with it overcoming local Treg-cell restraints. Interestingly, this CD8^+^ subtype was also the one that expressed the most complete cytotoxic armamentarium, including transcripts encoding: granzymes A, B and K, perforin, IFN-γ and Fas ligand; effector T cell markers such as Klrg1 and Nkg7; and key leukocyte brain-trafficking molecules such as Itga4 and Cx3cr1, itself (Figure 6H, Figure S6U).

Thus, symptomatic male TE4 mice have both a numerical and a qualitative defect in their meningeal Treg compartment. Experimental expansion of the global meningeal Treg population globally does not surmount this deficiency. Consequently, the subtype of CD8^+^ T cells that IL-10 should be restraining – the one best armed and best equipped to reach the brain – evades the tempering signal and accumulates in the meninges.

### Meningeal Treg cells are reduced in patients with primary tauopathies, while other lymphocyte populations are numerically unchanged

To weigh the relevance of our results on the mouse tauopathy model to human primary tauopathies, we dissected out the meningeal dura mater layer from autopsy subjects within 32 hours of expiration. The autopsy subjects included neuropathologically confirmed patients with FTLD-tau and PSP as well as control donors (HC) with no known neuropathology (Table 1). Exclusion criteria included active metastatic or locally advanced neoplasia, active infection or sepsis.

**Table 1.** Patient information.

| **Diagnosis** | **Age (years)** | **Sex** |
|---|---|---|
| **Healthy control** | unknown | Female |
| **Healthy control** | 93 | Male |
| **Healthy control** | 87 | Male |
| **Healthy control** | 86 | Male |
| **Healthy control** | 90+ | Male |
| **FTD** | 66 | Male |
| **FTD-ALS** | 64 | Male |
| **FTD** | 97 | Female |
| **FTD** | 75 | Male |
| **PSP** | 80 | Female |
| **FTD** | 86 | Female |

FTD: Frontotemporal dementia
PSP:Progressive supranuclear palsy
ALS: Amyotrophic lateral sclerosis

We developed a tissue-dissection and cell-dissociation protocol optimized for T-cell recovery from unfrozen samples and profiled the released cells by flow cytometry (Figure 7A, Figure S7). The representation of αβT, B and NK cells did not significantly differ between the control and tauopathy groups (Figure 7B); neither did the fractions of total CD4^+^ and CD8^+^ T cells (Figure 7C). However, Foxp3^+^CD4^+^ Treg cells were almost twice as sparse in the dura of tauopathy patients than in healthy-control tissue (13.0% vs 25.1%) (Figure 7D), a difference even greater than what we had observed in 9-11m–old TE4 vs E4 mice. Thus, the most evident immunological difference between mice with and without tauopathy is also observed in humans.

**Figure 7.**
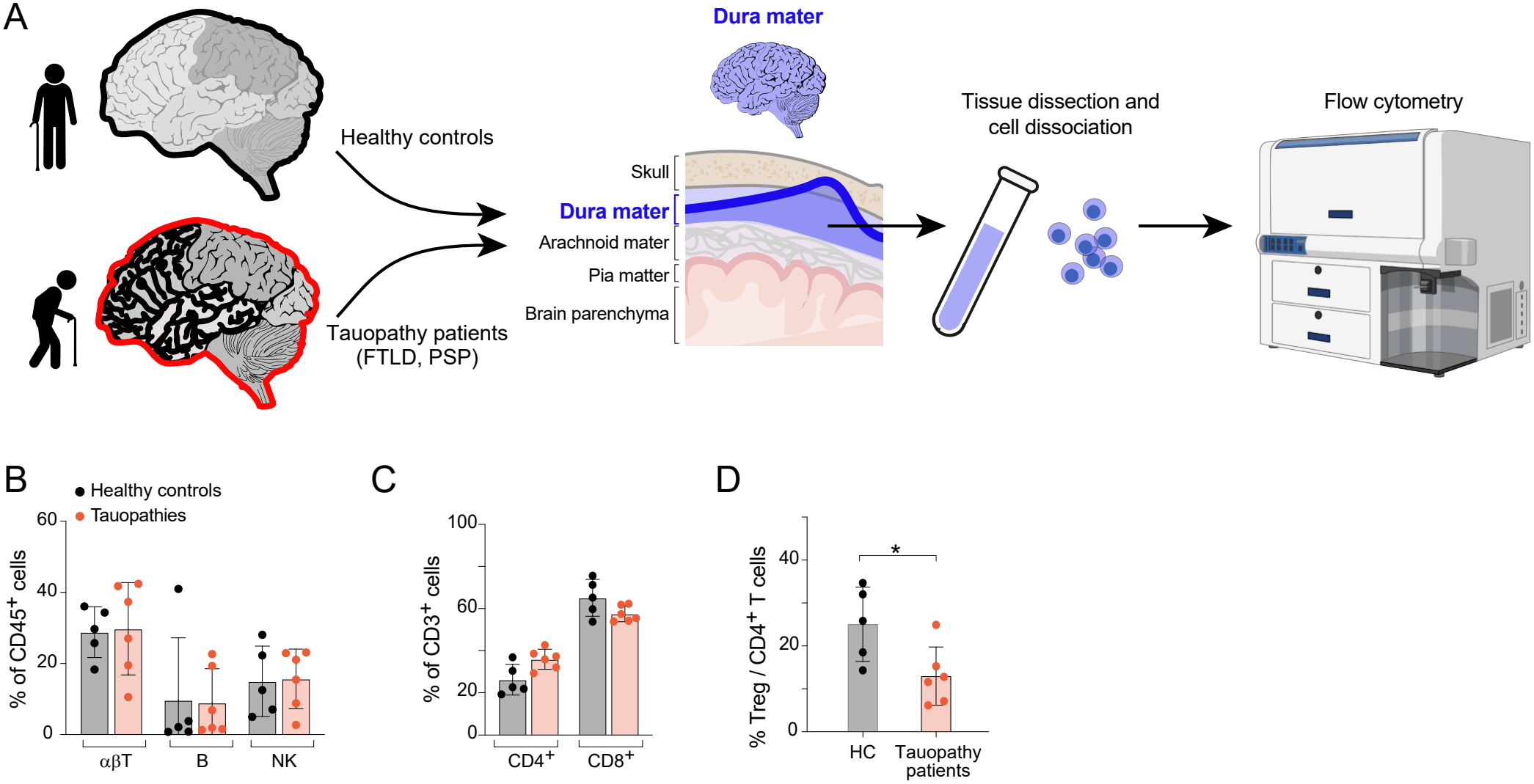
Treg representation is reduced in the dura mater of tauopathy patients. (A) Schematic of the experimental design. Dura mater from healthy controls (n=5) and tauopathy patients (FTLD, PSP, n=6) was dissected, dissociated and analyzed by flow cytometry. (B) Percentage of select immunocyte populations. (C) Percentage of T cell subsets. (D) Percentage of Treg. HC, healthy controls; FTLD, frontotemporal lobar degeneration; PSP, progressive supranuclear palsy. Each datapoint is from an individual donor. Mean ± SD; significance symbols as in Figure 1. Unpaired Student’s t test (B-D).

## DISCUSSION

Given the similar cascade of events that unfolds downstream of tauopathy development in TE4 mice and punctual depletion of meningeal Treg cells in standard B6 mice, we hypothesized that a defect in the meningeal Treg-cell compartment might drive or exacerbate tau-induced neurodegeneration and cognitive impairment in the well-established TE4 model of tauopathy. Herein, we established the veracity of this hypothesis. The most evident immunological difference in the dura of mice with and without tauopathy was a reduced representation of meningeal Treg cells in the former case. This difference held true across several axes of comparison: symptomatic vs pre-symptomatic male TE4 mice, symptomatic TE4 vs age-matched, non-symptomatic E4 males, and symptomatic TE4 males vs age-matched, pre-symptomatic TE4 females. In addition, Treg cells of symptomatic male TE4 mice showed reduced expression of the classical Treg-cell effector molecule, IL-10, indicating that tauopathy was associated with both a numerical and a functional meningeal Treg-cell defect. Depletion of activated Treg cells in pre-symptomatic female TE4 mice unleashed IFN-γ-producing T cells in the dura and brain, increased HP tau deposition, exacerbated atrophy of the EP cortex, and raised plasma NfL levels. The dura of patients with primary tauopathies showed a selective loss of the Treg compartment analogous to that of the TE4 tauopathy model.

Why is the representation of meningeal Treg cells reduced in tauopathy? The size of a tissue’s immunocyte compartment is set by the balance of cell recruitment, proliferation, survival and egress. Two of our findings narrow the search for causative agents. First, splenic Treg cells in the same male TE4 (vs E4) mice were unchanged in both representation and IL-10 production, which argues against a systemic or circulating factor. Second, cIL-2 treatment of male TE4 mice enlarged the meningeal Treg compartment without restoring normal IL-10 production, which situates the functional defect in meningeal Tregs themselves rather than in their supply from elsewhere. Two local inhibitory cues emerged as candidates from the transcriptional data, neither of them exclusive: complement and type I IFN.

Transcripts encoding members of the complement pathway (*C3* and *C4b*) rose selectively with age in the cortex and HP of TE4 mice of both sexes. Complement dysregulation has been implicated in age-associated synaptic and cognitive decline^74,75^ and contributes to glial inflammation, synapse loss, and neuronal injury in mouse models of amyloid and tau pathology, with genetic or pharmacological inhibition of C1q, C3, C3aR, or C5aR1 counteracting selected pathological and functional deficits ^76–82^. In humans, complement deposition at amyloid plaques and synapses, associations with CSF tau, and evidence of complement activation in primary tauopathies support its involvement in amyloid- and tau-associated pathology ^83–88^. In addition, genetic associations link complement receptor 1 (*CR1)* and the complement inhibitor, clusterin (*CLU*), to AD risk ^89,90^. Interestingly, a lymphocytic route to complement activation has recently been evidenced in several contexts: granzyme K cleaves C2 and C4 to assemble a C3 convertase, generating every effector molecule of the complement cascade in the absence of the canonical initiators ^91,92^. PD-1^+^TOX^+^CD8^+^ T cells expressing *Gzmk* accumulate with age in human blood ^93,94^ as well as in the brain of TE4 mice, where they exacerbate tau-driven neurodegeneration ^14^. We recovered both a PD-1^+^TOX^+^CD8^+^ population in the brain of symptomatic TE4 males and Gzmk^+^ CD8^+^ and CD4^+^ T-cell subtypes in the meninges. Complement fragments reaching the dura via CSF efflux or via production in the dura, itself, are capable of delivering a cue to local Treg cells that erodes their function: signaling through the C3a and C5a receptors diminishes Treg-cell suppressive function and proliferation ^95,96^, while blocking such signals stabilizes Foxp3 expression and restores normal levels of IL-10 and transforming growth factor (TGF)-β production ^97^.

IFN-response pathways ranked among those most enriched in the meninges of symptomatic TE4 males; they were also the pathways that rose most steeply with age in TE4 mice. Tau has been shown to engage IFN programs through microglial cGAS ^98^, and IFN-response signatures are enriched in the brain of AD patients, even more so in females ^99^. In an amyloidosis model, type I IFN signaling in microglia and neural cells contributes to synaptic loss and memory impairment, with IFNAR blockade rescuing both deficits ^100^. Type I IFNs restrain Treg-cell proliferation, survival and/or suppressive capacity in several settings: obesity ^101^, acute viral infection ^102^, chronic infection and tumors ^103^, and the NOD mouse model of type-1 diabetes, where it selectively and reversibly blocks IL-10 signaling in effector T and Treg cells ^104^.

A third potential factor limiting the accumulation of Treg cells in the tauopathy model is non-immunological. The function of meningeal lymphatics declines with age and in AD models ^12^. Since most meningeal Treg cells sit close to the dural sinuses, which the lymphatics track ^27,31,32^, deterioration of that route could alter the niche the Treg cells occupy and/or the cues the lymphatics provide them.

Whatever factor(s) is (are) responsible for the relative dearth of meningeal Treg cells in symptomatic TE4 males, the compromised compartment seems poorly equipped to recover when exogenously supplied with classical Treg-cell inducers. The meningeal-Treg pool is installed perinatally ^105^ and adapts to the local environment in order to survive and function optimally ^27^. After punctual ablation in healthy mice, the Treg pool is replenished by cells that maintain a lymphoid-organ phenotype rather than acquiring typical tissue features ^105^. Likewise, treatment of TE4 males with cIL-2, refilled the Treg compartment but did not revert its functional deficit.

Dysfunction of the Treg cells in the CSF or peripheral blood of patients with AD and mild cognitive impairment has been described ^23,106–108^. However, the status of meningeal Treg cells was not reported. Most studies entailing Treg-cell gain- or loss-of-function manipulations in mouse models of amyloid or tau have concluded that they have beneficial effects ^109–113^; although a detrimental role has also been reported, with transient Treg-cell depletion mitigating amyloid pathology and improving memory ^114,115^. However, none of these studies attempted local manipulation of Treg cells, localized the compromised Treg compartment to the meninges or nominate compromised Treg-cell effector pathways, as we did herein.

Our finding that the numerical deficit in meningeal Tregs of symptomatic TE4 mice is accompanied by a functional defect likely attributable to reduced IL-10 production is in line with past observations regarding both humans and mice. The case for an IL-10 defect in primary or secondary tauopathies is rooted in human genetics. Variants of the *IL10* promoter have been linked to the risk and pace of sporadic AD, independently of the *APOE* genotype. Low IL-10 production is a significant independent AD genetic risk factor, whereas the high-producer genotype trends towards protection ^116–122^ and, perhaps relatedly, is over-represented among extremely long-lived individuals ^123^. Within the CNS, IL-10 keeps microglia activation in check, delaying disease onset in models of amyotrophic lateral sclerosis ^124^, preventing microglia hyperactivation after peripheral endotoxin challenge ^125^, and ameliorating traumatic brain injury through IL-10–dependent Treg-to-microglial cell crosstalk ^126^. IL-10 secreted by Treg cells has also been reported to support neural stem cell proliferation after ischemic brain injury ^127^. Little IL-10 is produced within the brain parenchyma, while its receptor chains are expressed widely therein by microglia, astrocytes, neurons and vascular cells ^128^. IL-10 signals directly to neurons to provide trophic support and promote survival^67,129^; hence a cytokine delivered at the border can potentially be sensed throughout the parenchyma.

For AD models, the picture appears to be less settled at first glance but, in essence, the disagreement seems to reflect the amyloid/tau divide. Delivery of IL-10 by an adeno-associated virus (AAV) vector to neonatal mice increased plaque burden and reduced cognition, while IL-10 deficiency dampened innate immunity and alleviated pathology, both effects being channeled through microglial phagocytosis and amyloid clearance ^128,130,131^. The amyloid literature is not unanimous, however: AAV delivery of IL-10 to neurons in the APP+PS1 model enhanced neurogenesis and improved cognition ^132^. Tau models showed effects opposite to those observed in most of the amyloid models, with IL-10 deficiency exacerbating inflammation-induced tau pathology ^133^. Amyloid deposition raises the inflammatory tone without in and of itself driving neuronal loss, whereas tau-driven neurodegeneration depends on a T cell response^13,14,22^; so a cytokine that operates via restraint of T cells might well exert its impact in the tau and not the amyloid setting. More generally, cytokines – including IL-10 – having opposite effects at early and late stages of a disease course is not an infrequent occurrence ^134–137^.

Depletion of meningeal Treg cells increased the area of MHC-II^+^ cells least strongly in the HP and most evidently in the EP cortex area, the regions that also accumulated IFN-γ–producing T cells. The entorhinal cortex is the region where the tau pathology of AD first appears ^59,60^, is the principal relay between the HP and neocortex, and its thinning is among the earliest structural changes detectable by magnetic resonance imaging in AD patients ^59–66^. That the meningeal Treg-cell deficit exerts its strongest local effect in the EP cortices rather than the HP localizes the regulatory failure at the site where AD-associated degeneration is thought to begin.

As tau accumulates, the meningeal Treg compartment can no longer keep its excitatory effects under control so that the lymphocytes Treg cells had been reining in become activated, proliferate and drive neurodegeneration. Therapies based on Treg cells or their elicitors have already reached the clinic, with some encouragingly positive signals ^138–140^. Mutein or synthetic cytokines ^73^ could potentially be a partner therapeutic, supplying locally what the defective Treg compartment no longer makes. Much remains to be understood, but Treg cells at the brain’s borders have emerged herein as a check on the hallmark neuroinflammation of tauopathy.

## Acknowledgements

We gratefully acknowledge M. Henderson, and the Broad Genomics Platform for RNA-seq; L. Yang and O. Casey for computational help; C. Laplace for graphics; and the HMS Immunology Flow Cytometry Core.

## Data and materials availability

New data generated for this report have been deposited in the Gene Expression Omnibus (GEO) database under the accession number GSE353810. All other data needed to support the conclusions of the paper are present in the paper or the Supplementary Materials.

---

**Figure S1.**
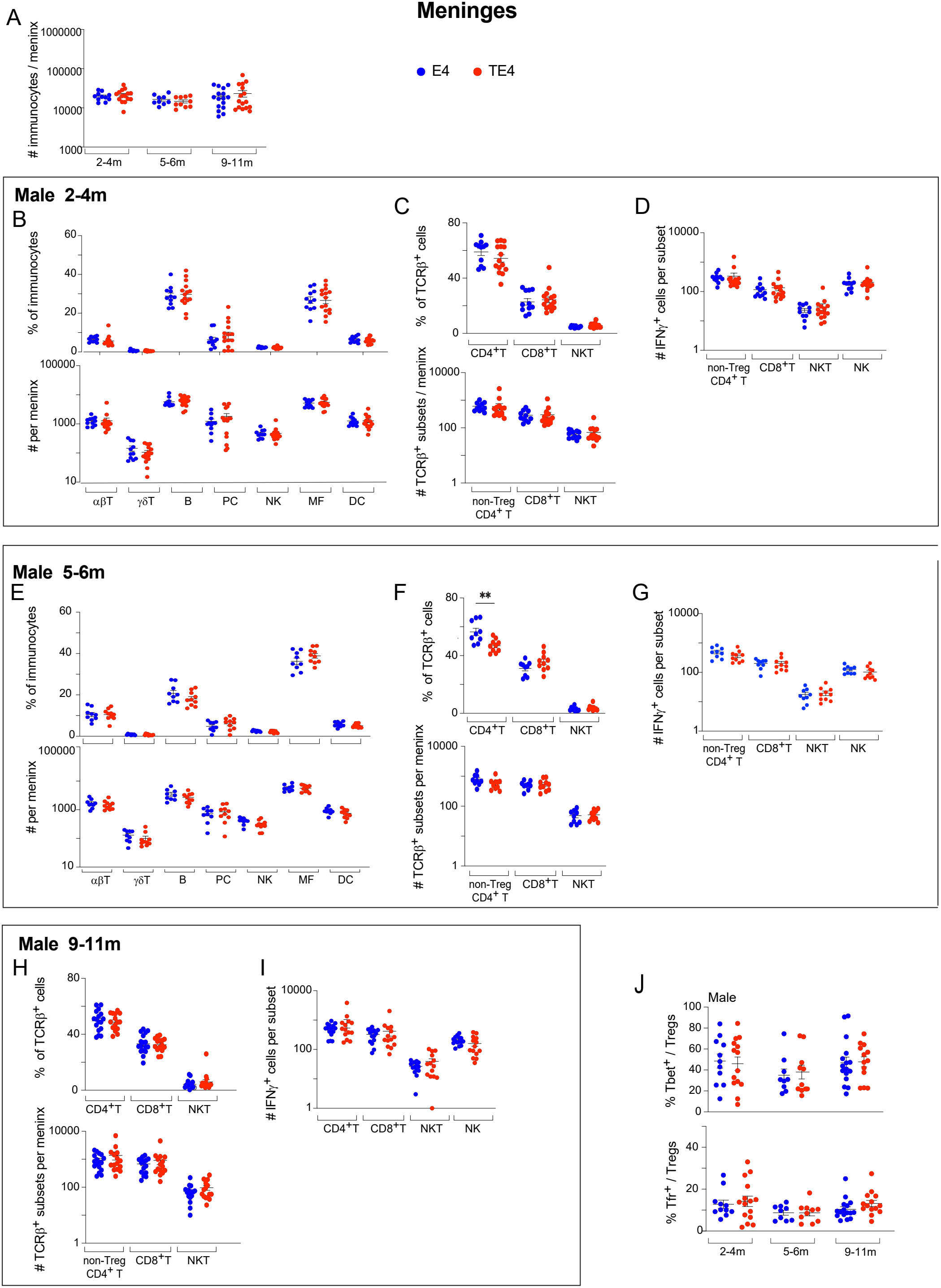
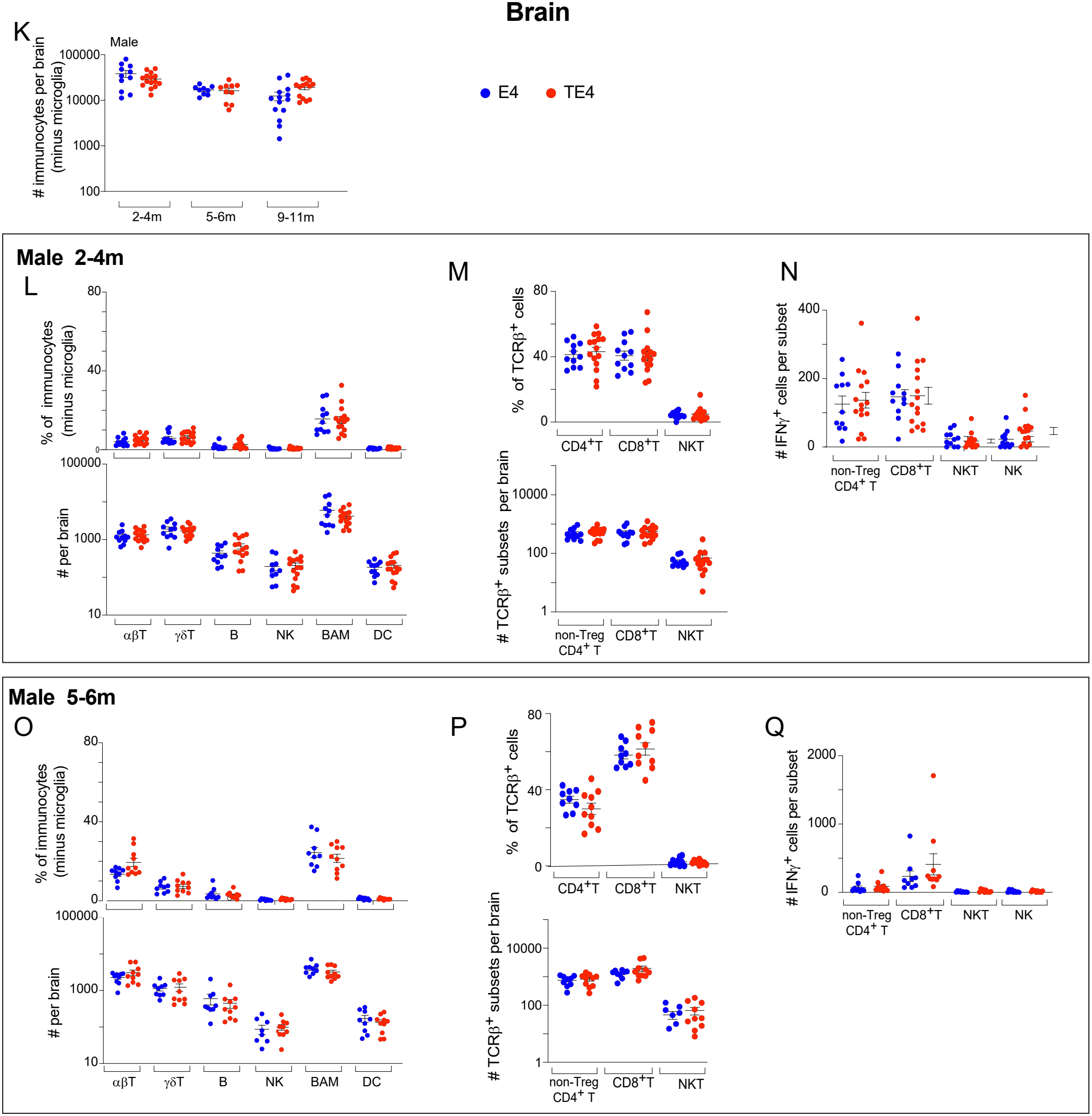
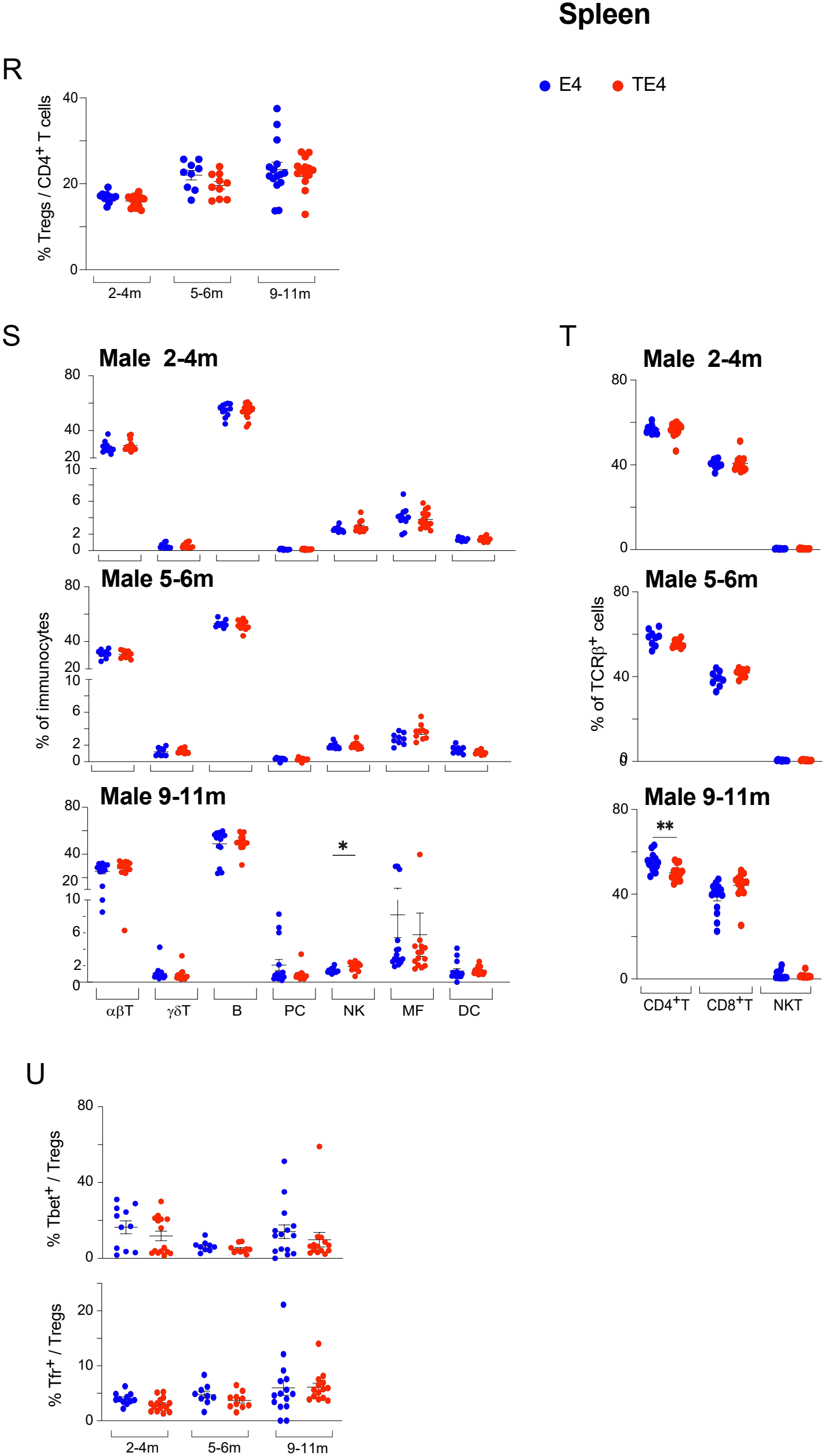
Age-dependent immunocyte profiles in male E4 and TE4 mice, related to Figure 1 Flow cytometry of male E4 (blue) and TE4 (red) mice at the timepoints in Figure 1A: meninges (A-J), brain (K-Q), and spleen (S-U). (A) Total immunocyte counts across timepoints in the meninges. (B) Frequencies (top) and counts (bottom) of select meningeal immunocyte populations at 2–4 months. (C) T cell subset frequencies (top) and counts (bottom) at 2–4 months. (D) Counts of major IFN-γ⁺ cell subsets at 2–4 months. (E–G) As in (B–D), at 5–6 months. (H, I) As in (C, D), at 9–11 months. (J) Frequencies of Th1-like (Tbet⁺, top) and Tfr-like (PD1+CXCR5+, bottom) Treg cells among meningeal Tregs across age. (K) Total immunocyte counts across timepoints in the brain (excluding microglia). (L–N) As in (B–D), for brain at 2–4 months. (O–Q) As in (L–N), at 5–6 months. (R) Splenic Treg frequencies across time points. (S) Frequencies of select splenic immunocyte populations at 2–4, 5–6, and 9–11 months (top to bottom). (T) Splenic T cell subset frequencies at 2–4, 5–6, and 9–11 months (top to bottom). (U) As in (J), for spleen. Tfr, follicular regulatory T cells. Dots, individual mice; mean ± SEM; n ≥ 15, pooled from ≥3 independent experiments. Unpaired Student’s t test (A-U). Other abbreviations and significance symbols as in Figure 1.

**Figure S2.**
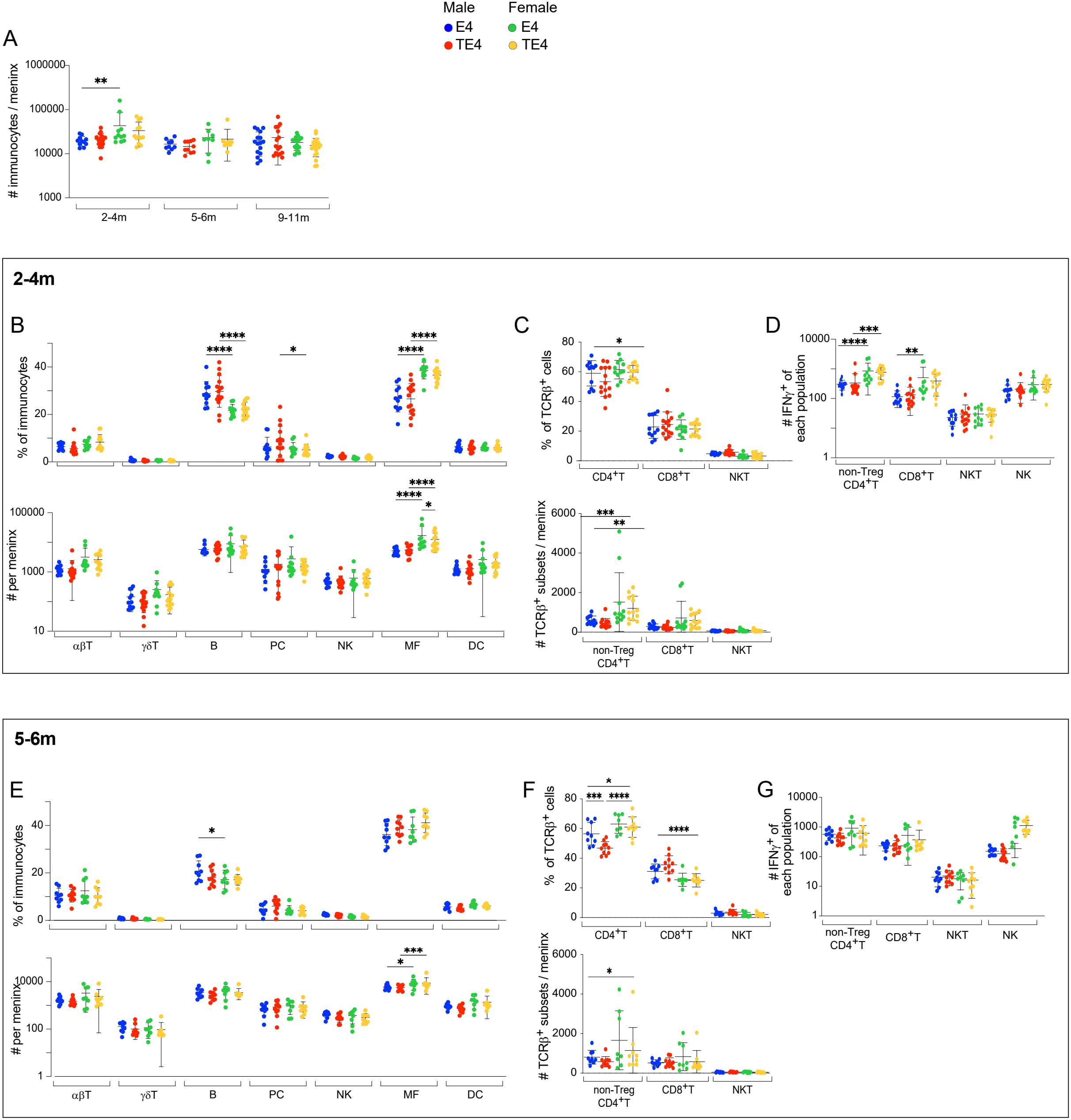
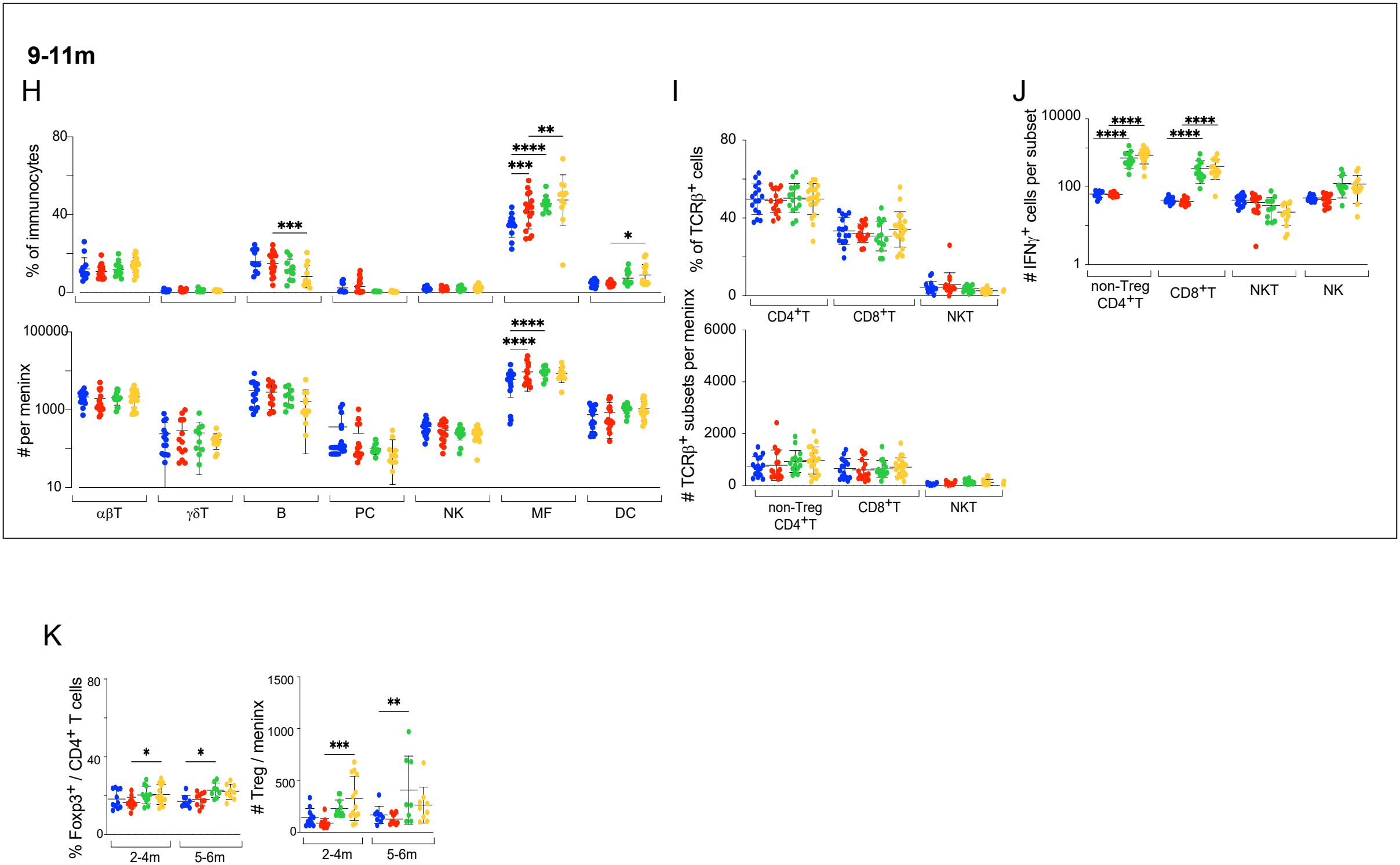
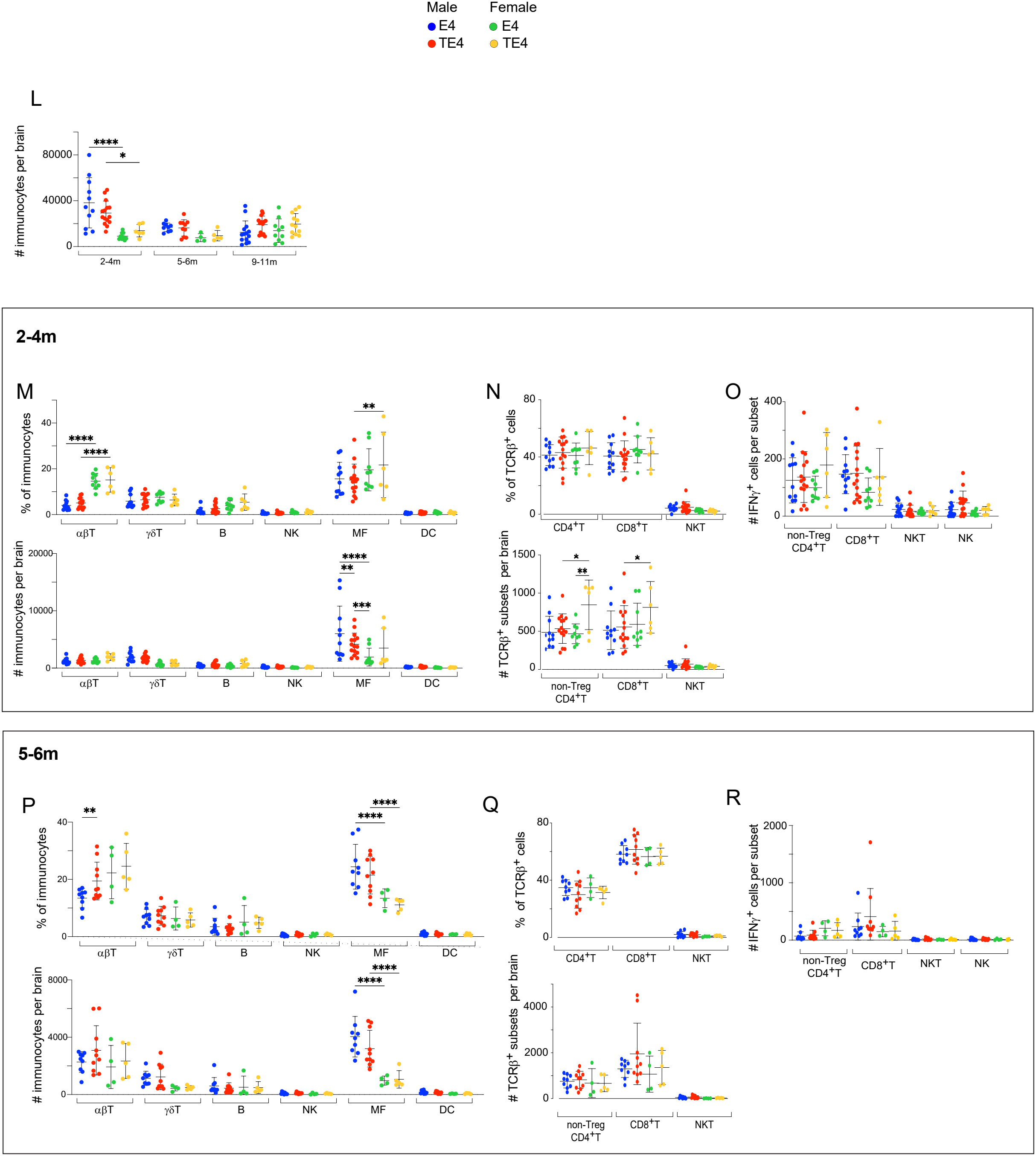
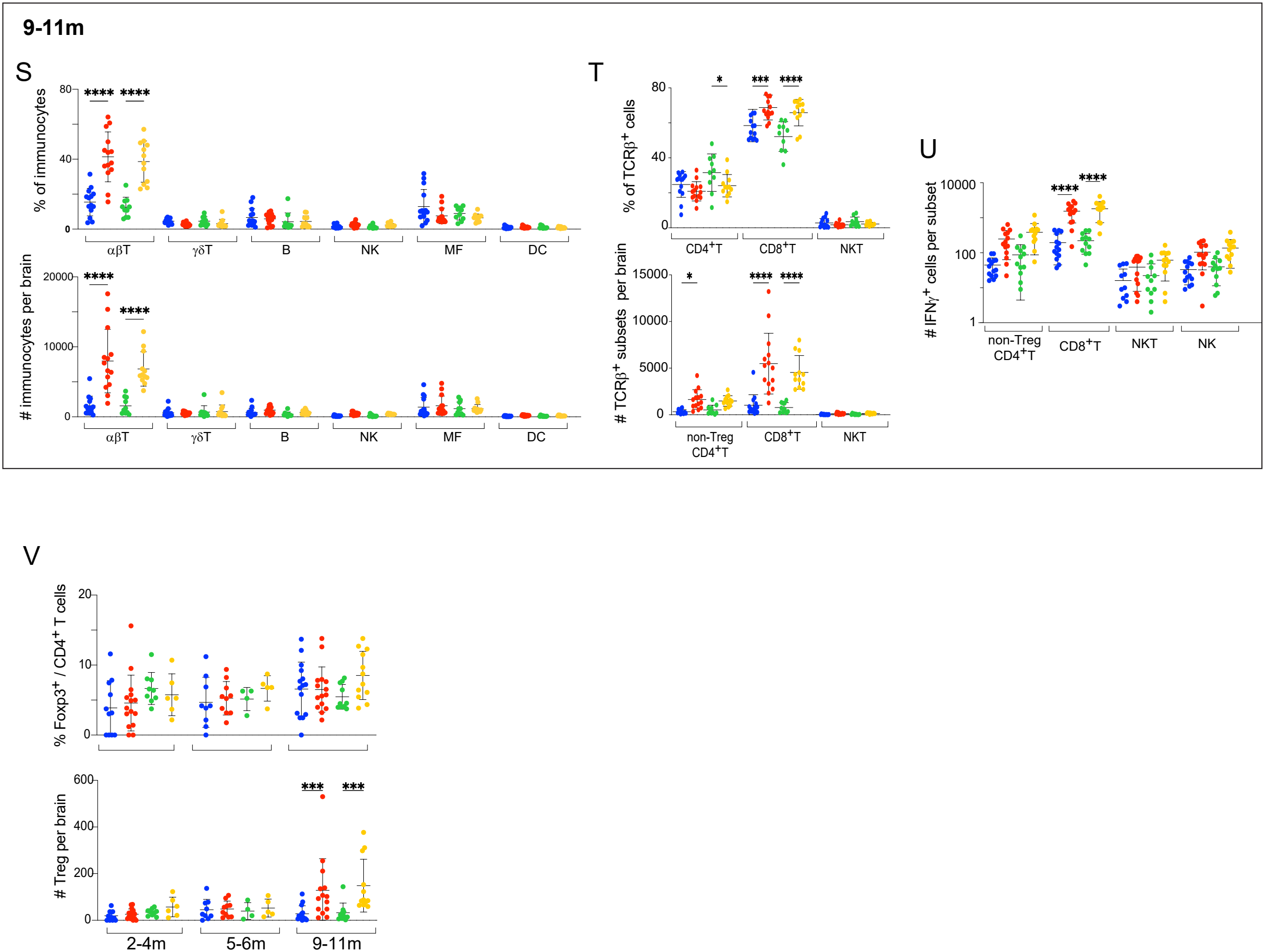
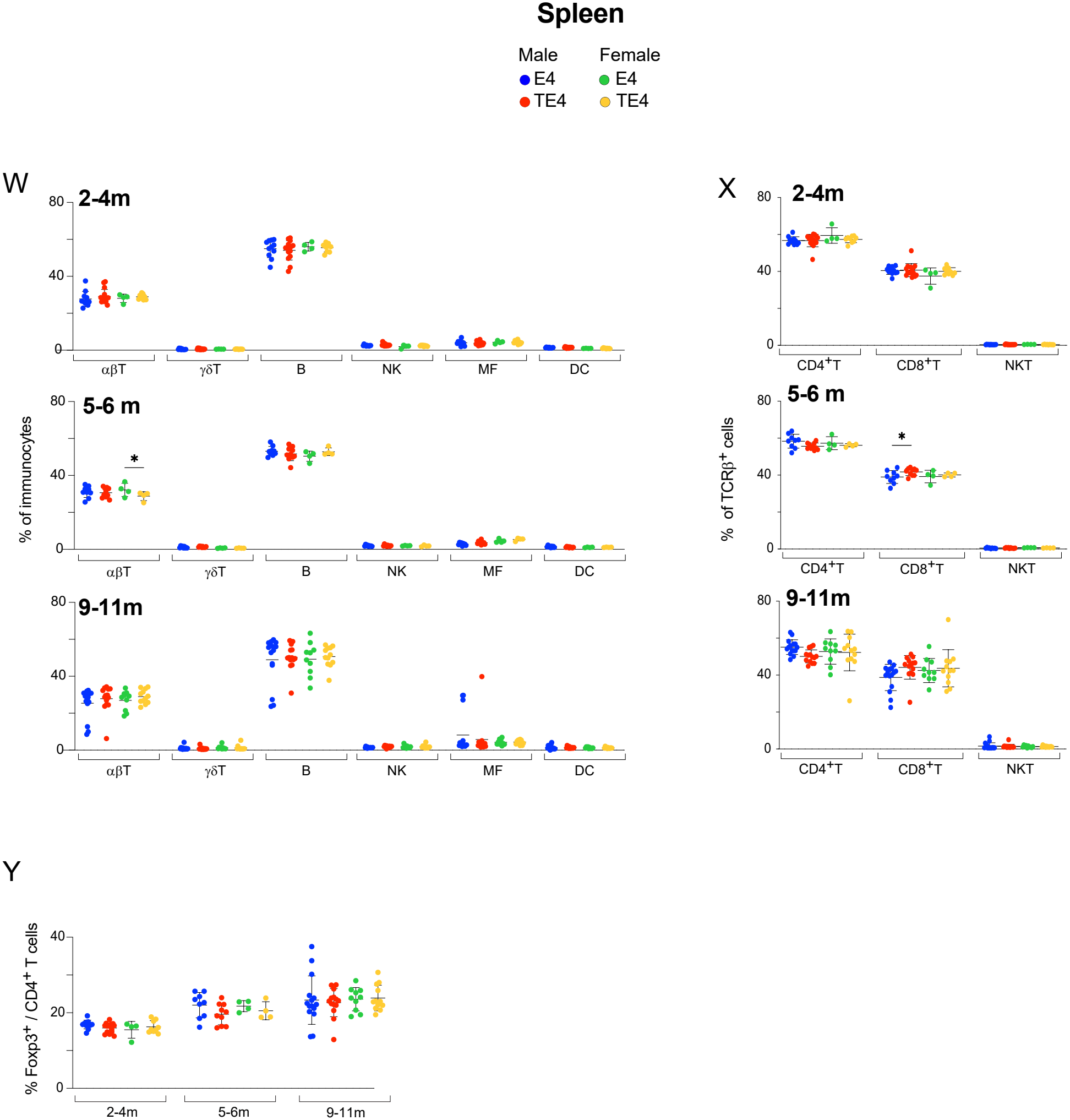
Sex- and age-dependent immunocyte profiles in E4 and TE4 mice, related to Figure 3 Flow cytometry of male E4 (blue), male TE4 (red), female E4 (green), and female TE4 (orange) mice at the time points in Figure 1A, from meninges (A–K), brain (L–V), and spleen (W–Y). Male data are reused from Figures 1 and S1 for the corresponding time points and cell populations. (A) Total meningeal immunocyte counts across time points. (B) Frequencies (top) and counts (bottom) of select meningeal immunocyte populations at 2–4 months. (C) T cell subset frequencies (top) and counts (bottom) at 2–4 months. (D) Counts of major IFN-γ⁺ cell subsets at 2–4 months. (E–G) As in (B–D), at 5–6 months. (H–J) As in (B–D), at 9–11 months. (K) Meningeal Treg cell frequencies (left) and counts (right) at 2–4 and 5–6 months. (L) Total brain immunocyte counts across time points (excluding microglia). (M–O) As in (B–D), for brain at 2–4 months. (P–R) As in (M–O), at 5–6 months. (S–U) As in (M–O), at 9–11 months. (V) Brain Treg cell frequencies (top) and counts (bottom) across time points. (W) Frequencies of select splenic immunocyte populations at 2–4, 5–6, and 9–11 months (top to bottom). (X) Splenic T cell subset frequencies at 2–4, 5–6, and 9–11 months (top to bottom). (Y) Splenic Treg frequencies among CD4⁺ T cells across time points. Dots, individual mice; mean ± SD; n ≥ 4, pooled from ≥3 independent experiments. Two-way ANOVA (A–Y). Abbreviations and significance symbols as in Figure 1.

**Figure S3.**
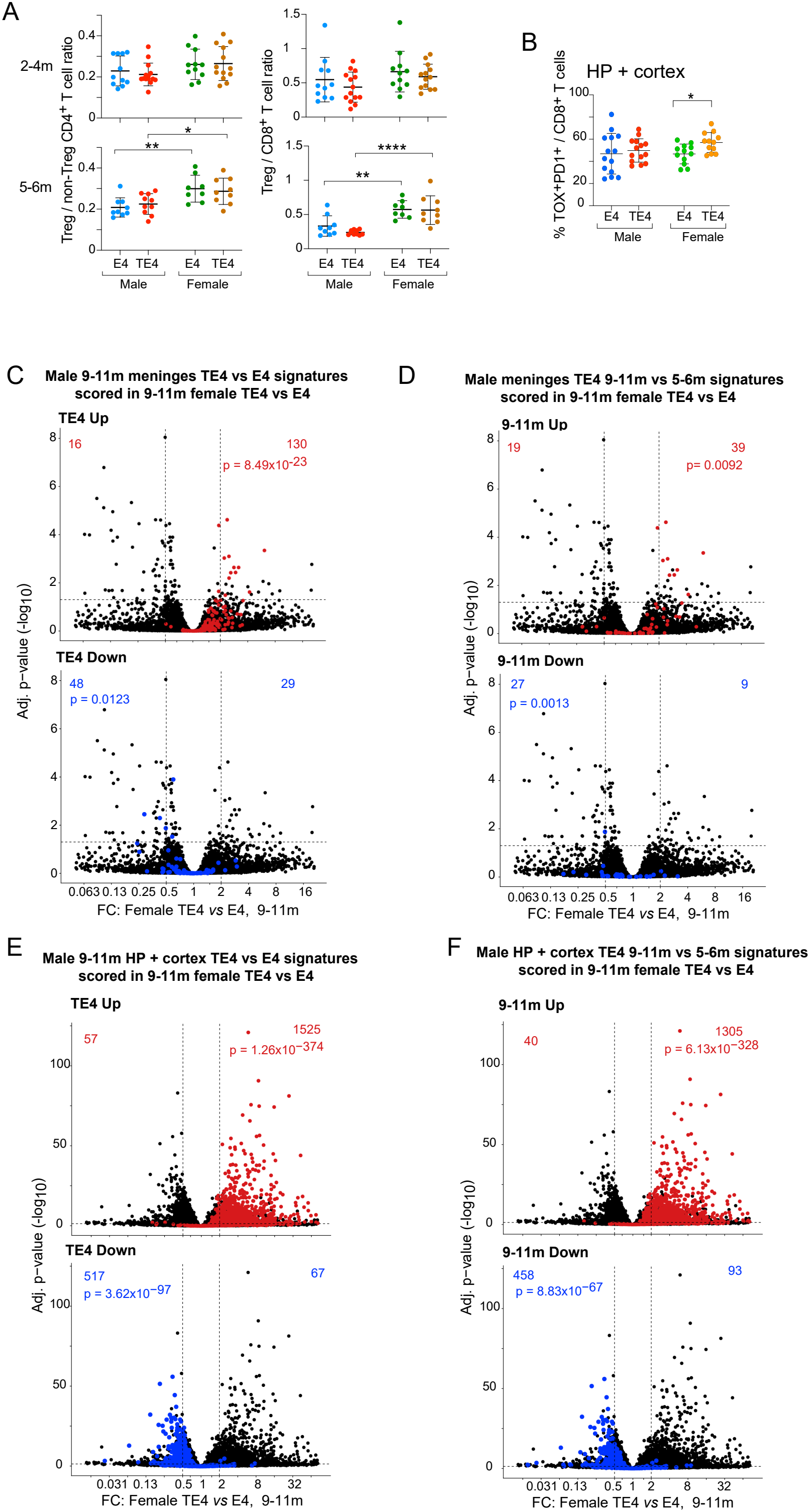
Sex comparisons of T cell phenotypes and tauopathy-associated transcriptional signatures, related to Figure 3 Genotype and sex colors in (A, B) as in Figure 3. (A) Meningeal Treg:non-Treg CD4⁺ (left) and Treg:CD8+ (right) T cell ratios at 2–4 (top) and 5–6 (bottom) months. (B) Frequency of TOX⁺PD-1⁺ cells among CD8⁺ T cells in HP+C at 9–11 months. (C) Female meningeal TE4-versus-E4 volcano plots at 9–11 months, overlaid with male TE4-versus-E4 DEG signatures from Figure 2A. (D) As in (C), using male TE4 aging signatures (9–11 versus 5–6 months). (E, F) As in (C, D), for HP+C, with male TE4-versus-E4 DEG signatures from Figure 2D. Meningeal RNA-seq replicates: 5–6 months, n = 3/group; 9–11 months, male E4/TE4, n = 3/2; female E4/TE4, n = 2/3. HP+C RNA-seq replicates: 5–6 months, n = 3/group; 9–11 months, E4, n = 3 and TE4, n = 2 per sex. Dots, individual mice (A, B); mean ± SD; n ≥ 8, pooled from ≥3 independent experiments. Two-way ANOVA (A, B); p values were calculated by one-sided Fisher’s exact tests for overrepresentation of signature genes on the right (FC>1) or left (FC<1) side of the background volcano (C–F). Abbreviations and significance symbols as in Figures 1 and 2.

**Figure S4.**
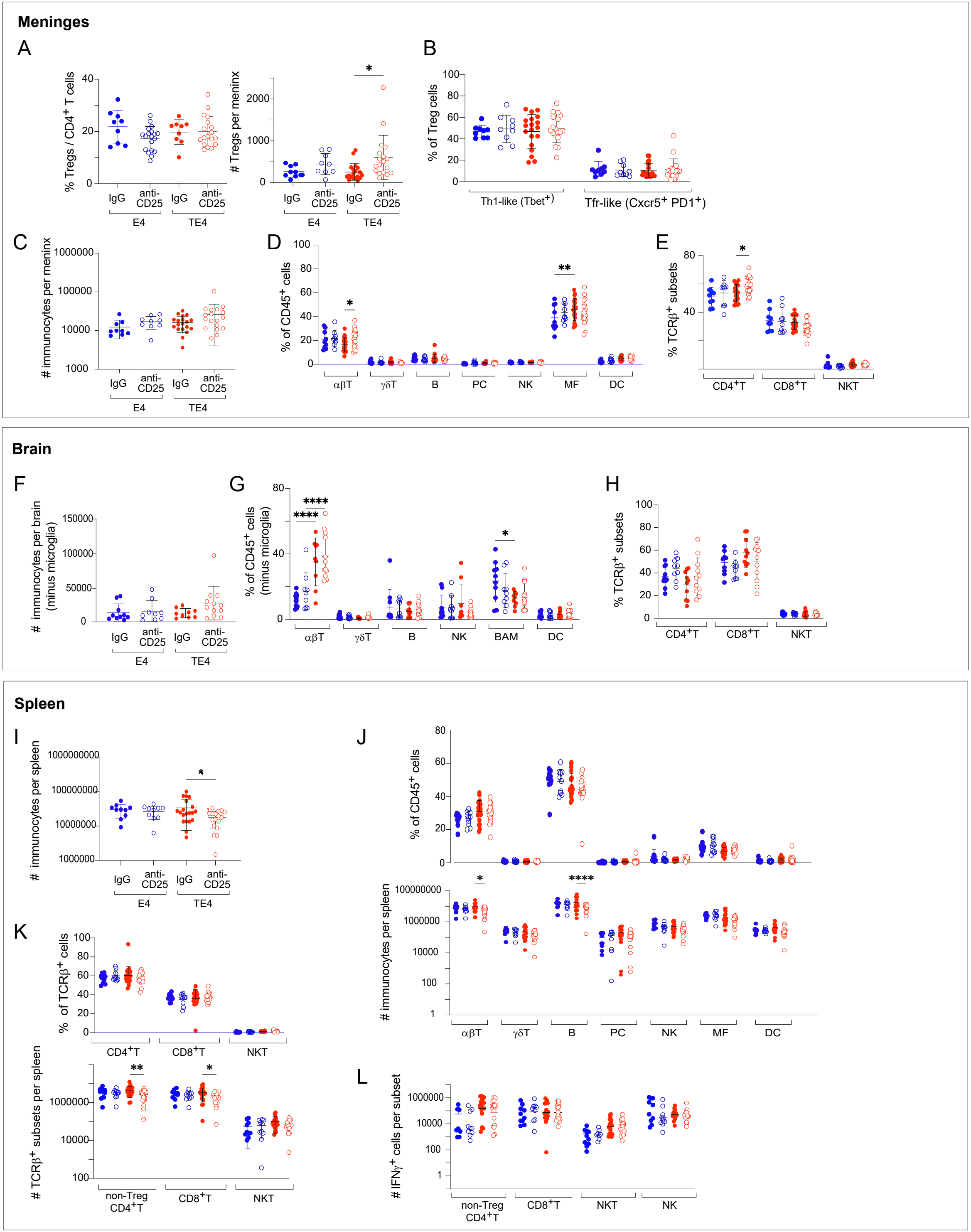
Immunocyte profiles following intraventricular anti-CD25 treatment, related to Figure 4 Female E4 and TE4 mice treated as in Figure 4A; symbols as in Figure 4. Flow cytometric analysis at 9.5 months of meninges (A-E), brain (F-H), and spleen (I-L). (A) Frequency of Treg cells (left) and counts (right). (B) Frequency of Th1-like (Tbet⁺) and Tfr-like (CXCR5⁺PD-1⁺) cells. (C) Total immunocytes counts. (D) Selected immunocyte frequencies. (E) Major T cell subset frequencies (F-H) As in (C-D) in brain. (I) As in (C) in spleen. (J) Selected immunocyte populations frequencies (top) and counts (bottom). (K) T cell subset frequencies (top) and counts (bottom). (L) Splenic IFN-γ⁺ cell subset counts. Brain immunocyte analyses exclude microglia. Dots, individual mice; mean ± SD; n ≥ 9, pooled from ≥12 independent experiments. Two-way ANOVA (A-L). Other abbreviations and significance symbols as in Figure 1.

**Figure S5.**
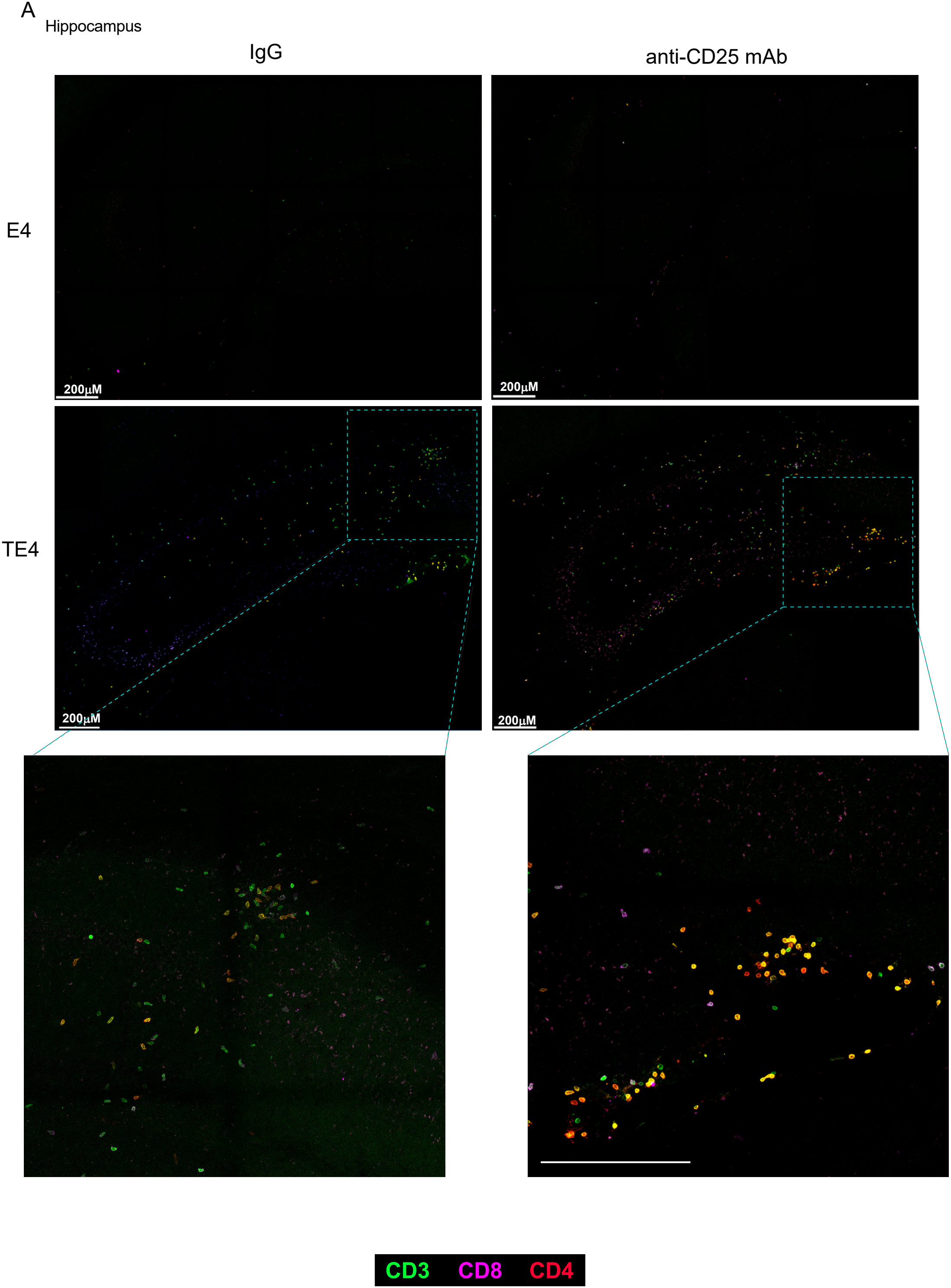
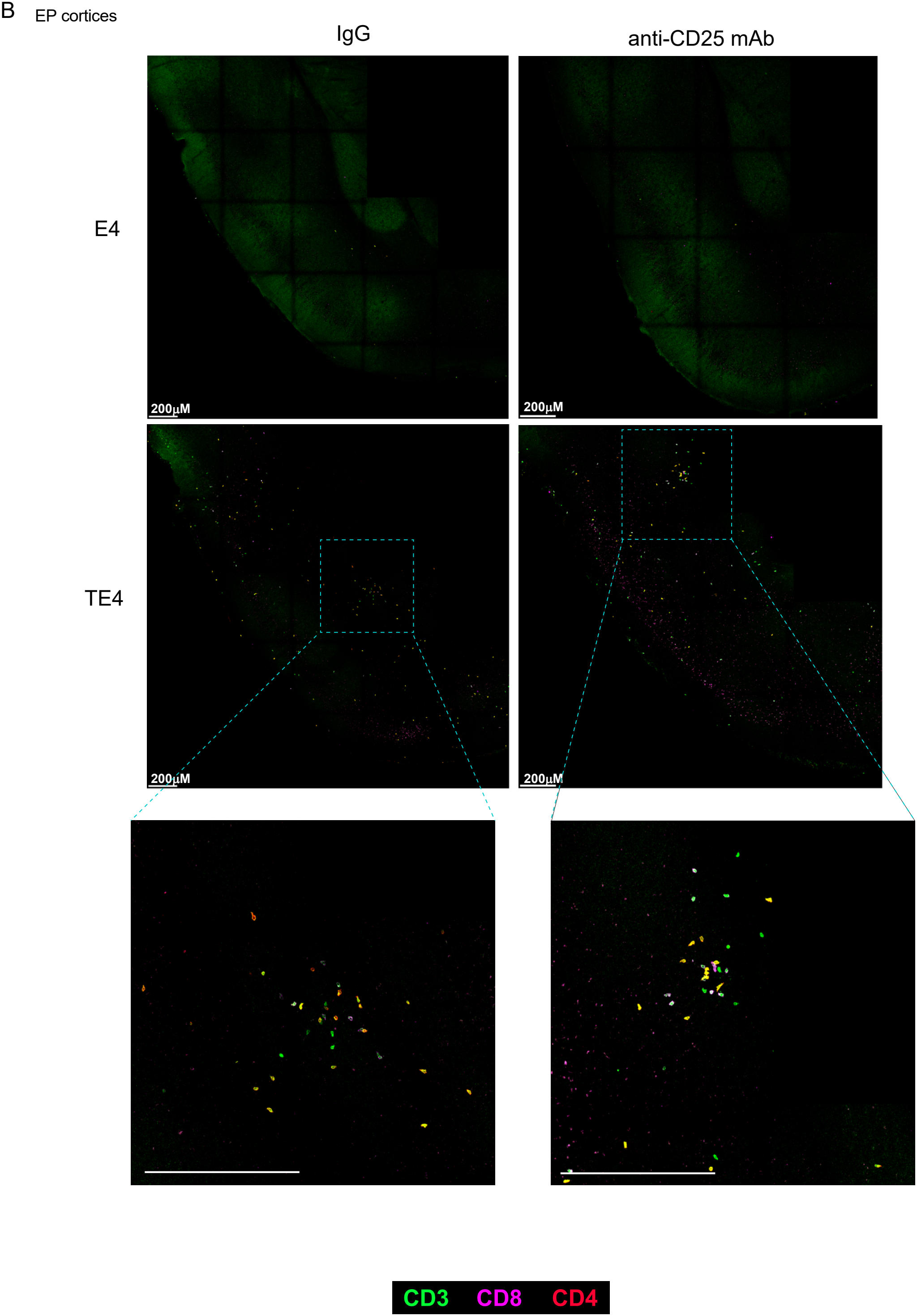
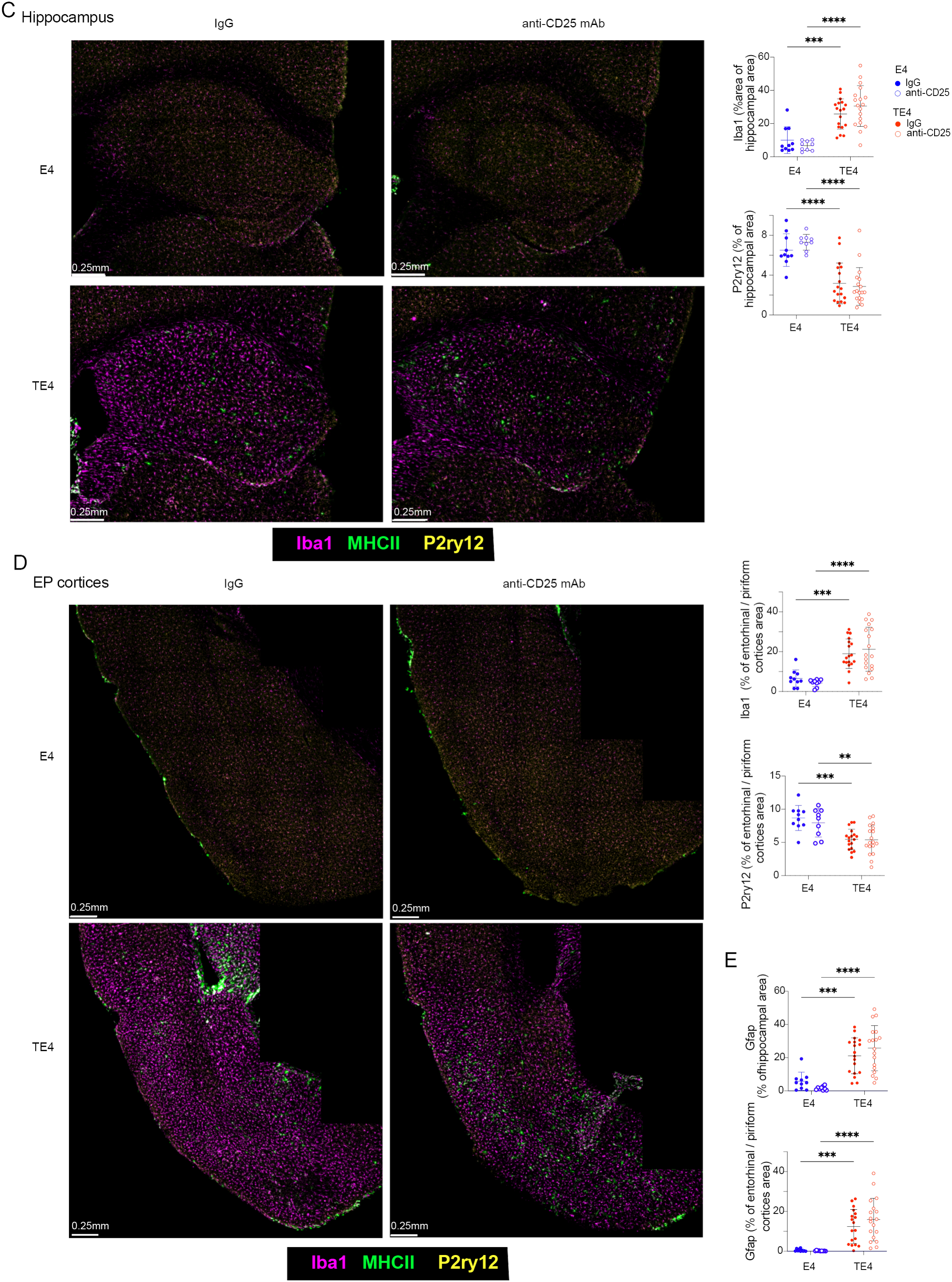
Brain T cell localization and glial profiles following anti-CD25 treatment, related to Figures 4 **and 5** Mice, treatment, and plotting symbols as in Figure 4. (A,B) Representative CD3 (green), CD8 (magenta), and CD4 (red) staining in HP (A) and E+PC (B). Lower images enlarge boxed TE4 regions. Scale bars, 200 μm. (C, D) Representative Iba1 (magenta), MHC-II (green), and P2RY12 (yellow) staining (left), with Iba1⁺ (upper right) and P2RY12⁺ (lower right) area quantification in HP (C) and E+PC (D). Scale bars, 0.25 mm. (E) GFAP⁺ area in HP (top) and E+PC (bottom). Dots, individual mice (C–E); mean ± SD; n ≥ 9, pooled from ≥12 independent experiments. Two-way ANOVA (C-E). Abbreviations and significance symbols as in Figures 1 and 4.

**Figure S6.**
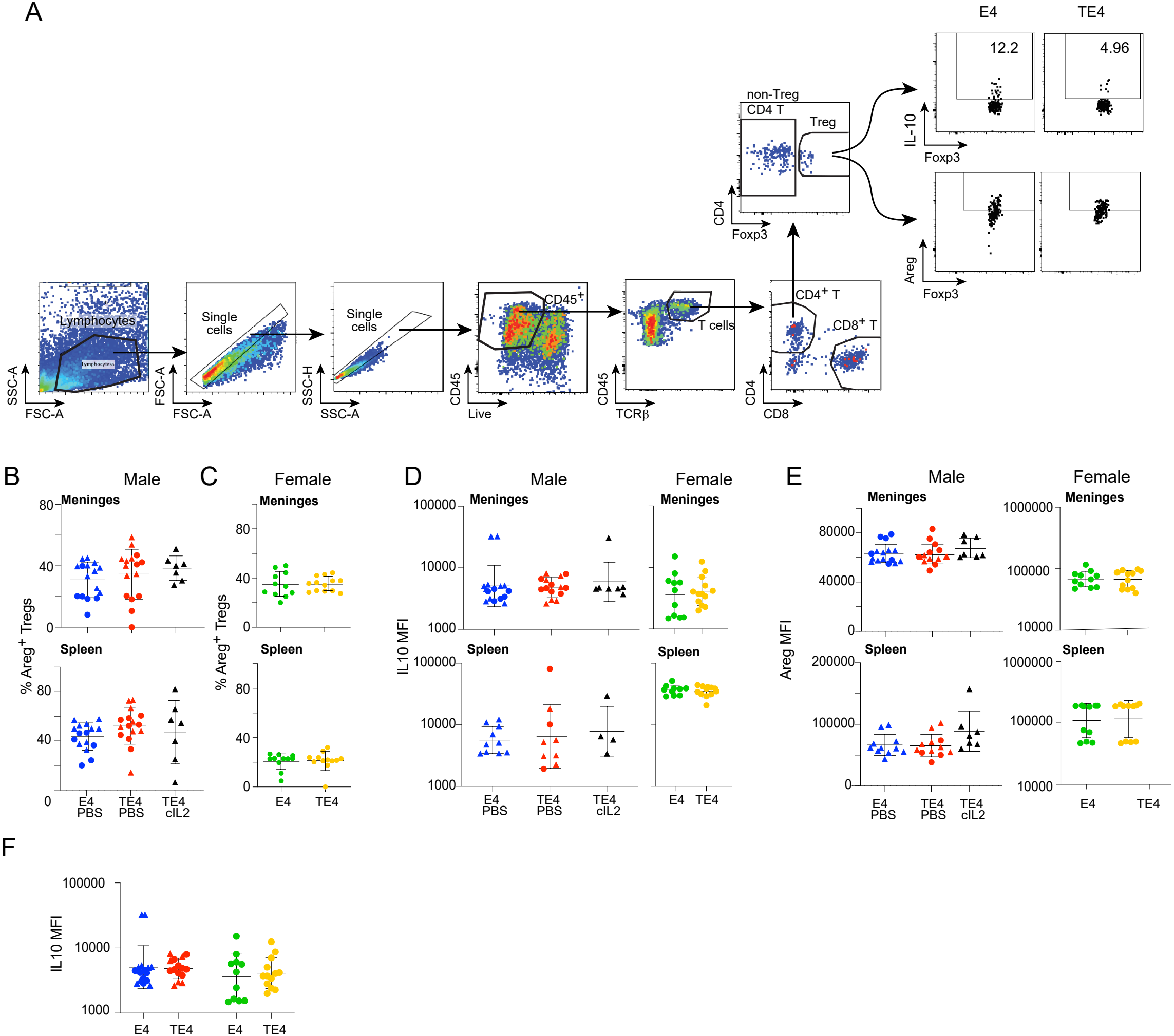
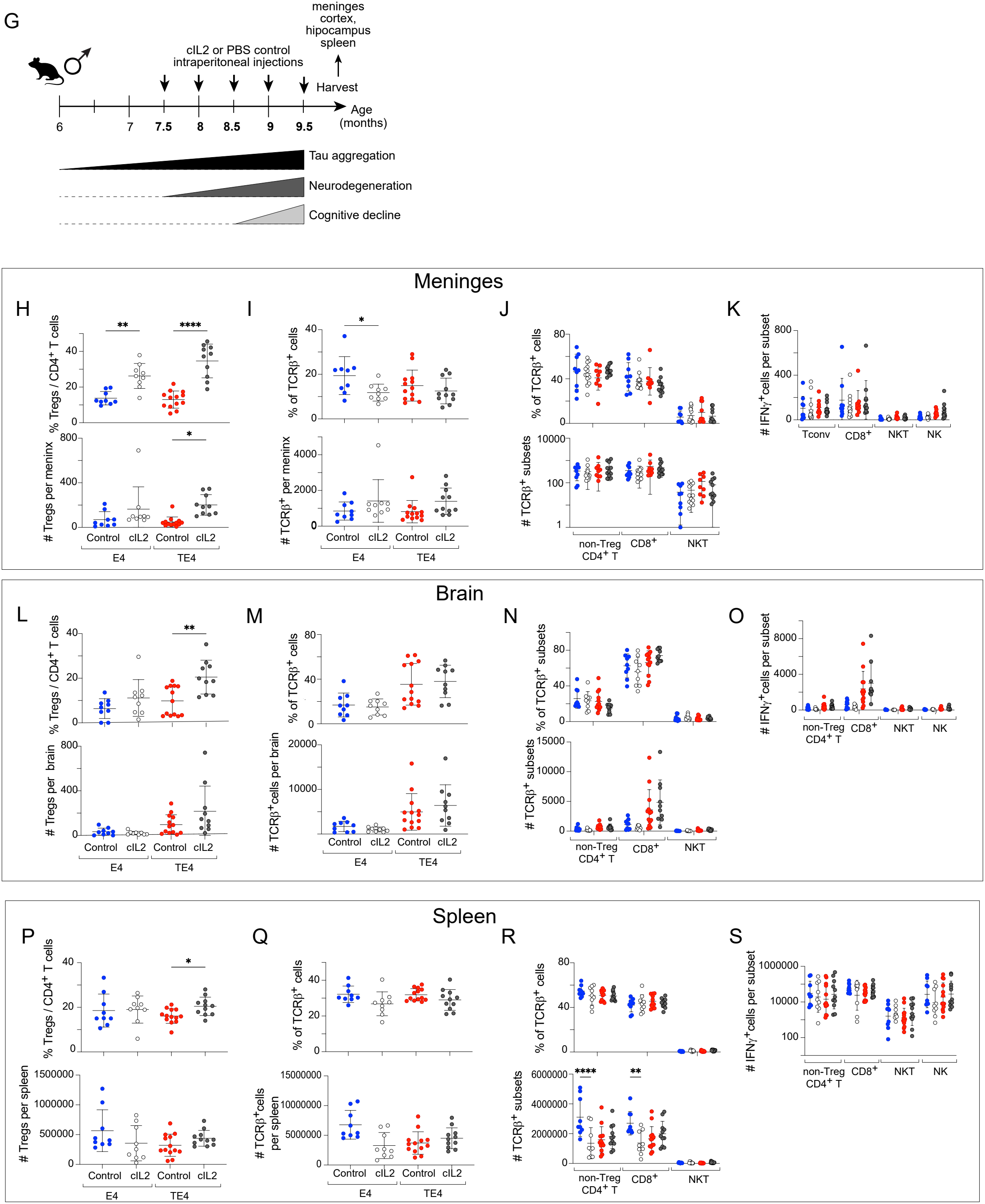
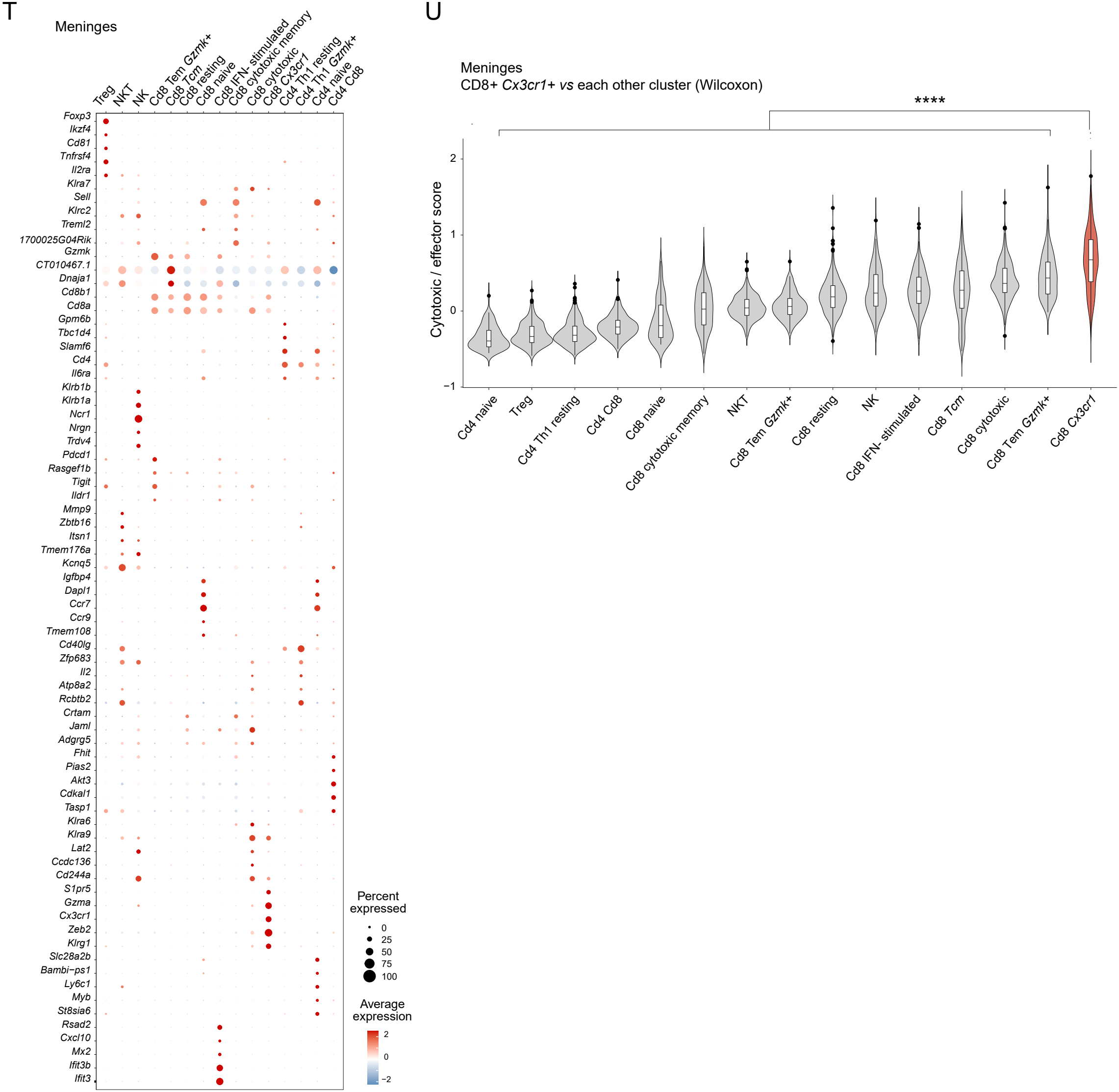
Treg cytokine expression, systemic cIL2 responses, and meningeal T cell states, related to Figure 6 (A–F) Flow cytometry of E4 and TE4 mice aged 9–11 months; genotype, sex, and treatment symbols as in Figure 6. (A) Representative gating strategy. (B) Areg⁺ Treg frequencies in male meninges (top) and spleen (bottom). (C) As in (B), for females. (D) IL-10 MFI in males (left) and females (right); meninges, top; spleen, bottom. (E) As in (D), for Areg. (F) Meningeal IL-10 MFI by sex and genotype; data reused from (D). (G) Schematic of the cIL2 treatment paradigm. (H–S) Flow cytometry of meninges (H–K), brain (L–O), and spleen (P–S). E4 controls, blue; E4+cIL2, open symbols; TE4 controls, red; TE4+cIL2, gray. (H) Treg frequencies (top) and counts (bottom). (I) T cell frequencies among immunocytes (top) and counts (bottom). (J) T cell subset frequencies (top) and counts (bottom). (K) Counts of major IFN-γ⁺ cell subsets. (L–O) As in (H–K), for brain. (P–S) As in (H–K), for spleen. (T, U) Meningeal scRNA-seq reanalysis from ref.13. as in Figure 6. (T) Dot plot of cluster marker expression. Dot size, expressing-cell fraction; color, mean expression. (U) Cytotoxic/effector module scores by cluster; CD8⁺ Cx3cr1⁺ T cells compared with each other cluster. Areg, amphiregulin; MFI, mean fluorescence intensity; i.p., intraperitoneal. Dots, individual mice (B–F, H–S); mean ± SD; n ≥ 4, pooled from ≥4 independent experiments Two-way ANOVA (B–F, H–S); one−sided Wilcoxon test with Benjamini–Hochberg–adjusted (U). Other abbreviations and significance symbols as in Figures 1 and 6.

**Figure S7.**
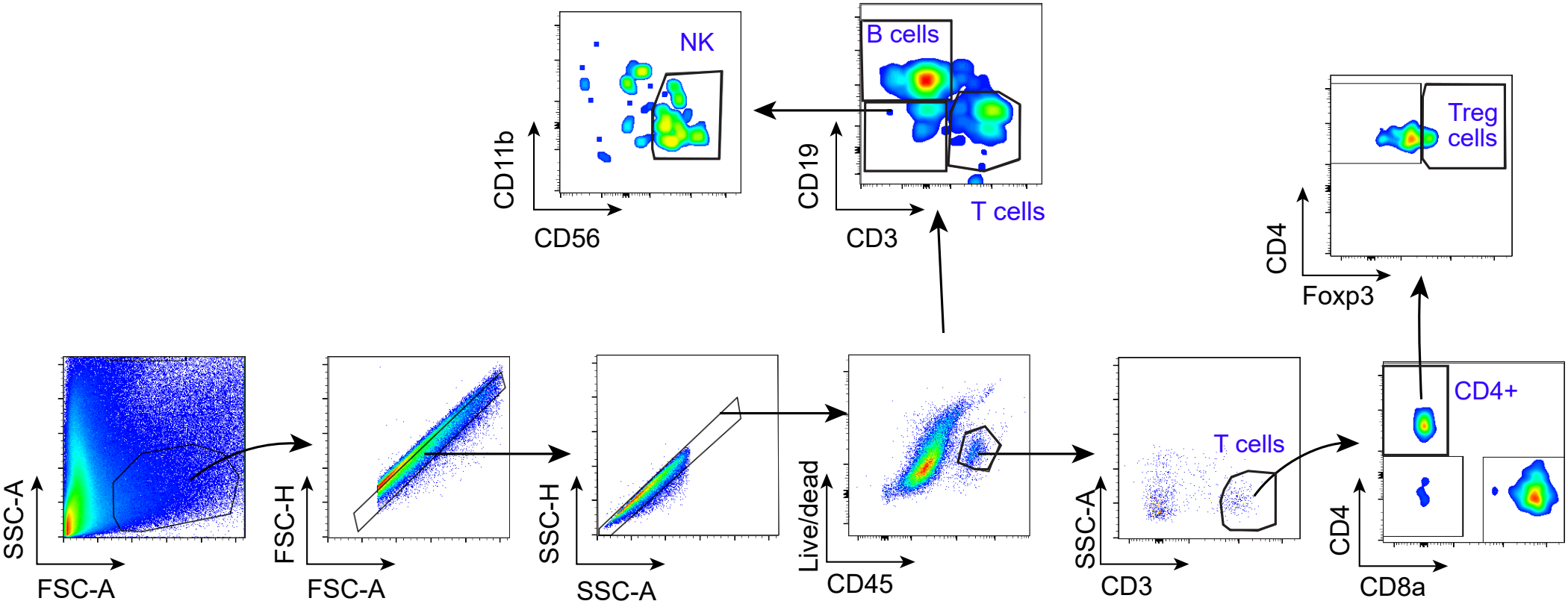
Gating strategy for human dural immunocytes, related to Figure 7 Representative gating strategy for live singlet CD45⁺ immunocytes, CD3⁺ T cells, CD19⁺ B cells, CD3⁻CD19⁻CD56⁺ NK cells, CD4⁺ and CD8⁺ T cells, and CD4⁺Foxp3⁺ Tregs from human dura mater.

## Experimental model

### Mice

PS19 tau transgenic mice harboring a mutant 1N4R *MAPT* transgene encoding the P301S mutation driven by the mouse prion protein promoter (Jackson Laboratories, stock no. 008169) were backcrossed to C57BL/6 mice (Charles River, stock no. 027) for more than 10 generations. These mice were then crossed to human *APOE4* knock-in mice on the B6 background, in which the endogenous mouse *Apoe* was replaced by the human *APOE* gene flanked by LoxP sites ^141^, to generate *APOE4*-homozygous PS19 tau transgenic mice (abbreviated as TE4 mice). All mice were bred and housed in a specific-pathogen-free mouse facility under a 12h light-dark cycle with *ad libitum* access to food and water. Maintenance of these mice and all experiments performed on them are in accordance with protocols approved by the Institutional Animal Care and Use Committee (IACUC) at the Washington University School of Medicine.

### Human research participants

All procedures were performed under protocols approved by Institutional Review Boards at Massachusetts General Hospital. In all cases, informed consent for research was obtained from legal guardian in accord with IRB and Massachusetts law. All patients’ data and samples were coded and handled according to NIH guidelines to protect patients’ identities.

Post-mortem tissue from healthy or primary tauopathy participants was selected based postmortem confirmation of diagnosis, postmortem interval of less than 32 hours, and absence of a history of sepsis or acute stroke. Eleven donors were included: five healthy controls (four males and one female), four with frontotemporal dementia (FTD; two males and two females), one male with FTD and amyotrophic lateral sclerosis (FTD–ALS), and one female with progressive supranuclear palsy (PSP). Individual diagnoses, ages, and sex are provided in Table 1.

### Osmotic pump intracerebroventricular delivery of antibodies

A rat anti-CD25 monoclonal antibody (Leinco, clone PC61, C2845) or the IgG1 isotype control antibody (Leinco, clone GL113, R1379) was diluted in artificial cerebrospinal fluid (CSF) (Tocris, 3525) at 0.43 mg/mL. The antibodies were then loaded into 200 µL osmotic pumps (Alzet, 2004) with a 4-week release duration and an infusion rate of 0.28 µL/hr (lot-specific). The antibodies were released at a working rate of 20 µg/week. The osmotic pumps were then connected to a cannula via a 3 cm catheter (Alzet, Brain infusion kit III, 0008851). A single 0.5 mm depth-adjustment spacer was attached to the base of the cannula to achieve a penetration depth of 2.5 mm. The entire procedure of osmotic pump preparation was performed in a biosafety cabinet for sterility. The fully assembled osmotic pumps were then immersed in sterile Dulbecco’s PBS (DPBS; Gibco, 14190136) with the catheter and cannula hanging above the surface in a 50 mL centrifuge tube at 37°C for 48 hours. This *in vitro* priming step is to ensure the osmotic layer within the pumps fully soaks up fluid and reaches a working temperature at the start of surgical implantation.

For the initial implantation surgery, mice were anesthetized with vaporized isoflurane (induction: 5% isoflurane in oxygen; maintenance: 1.5-2% isoflurane in oxygen; flow rate: 0.3 I min^-1^) and immobilized in a stereotaxic frame (David Kopf Instruments). Mice had their skin between their eyes and their nape shaved, and the surface skin was disinfected with 70% ethanol wipes and Betadine. An anterior-to-posterior incision was made to expose the skull. A subcutaneous pocket was first created on the back of the mouse to house the pump and the catheter by inserting a curved hemostat through the incision. The cannula (with a 2.5 mm penetration depth) was inserted into the right lateral ventricle (coordinates: ML = 1.0 mm; AP =-0.5 mm relative to bregma). The base of the cannula was attached to the skull surface using a cyanoacrylate glue (Alzet, 0008671) and was held in place for 2 min to ensure solid attachment. The incision was closed using 5 mm wound clips, followed by application of antibacterial ointment on the skin surface. Immediately after surgery, mice were given a single subcutaneous administration of bupivacaine (50 µL, 2 mg/kg of body weight) under the nape and were allowed to recover on a 37°C heating pad. Mice were monitored for the first 96 h post-surgery.

For the pump replacement surgery, mice were anesthetized the same way as the initial implantation surgery. The skin overlaying the inserted pump was shaved and was disinfected using 70% ethanol wipes and Betadine. A medial-to-lateral incision was made over the pump. The empty pump was carefully detached from the assembly while keeping the catheter and cannula in place. The removed pumps were later checked for complete depletion by aspirating any residual solution remaining in the pumps via a syringe. A newly loaded pump was then reattached to the assembly and inserted back into the subcutaneous pocket. The incision was similarly closed using 5 mm wound clips, followed by application of antibacterial ointment on the skin surface. Immediately after surgery, mice were given a single subcutaneous administration of bupivacaine (50 µL, 2 mg/kg of body weight) around the subcutaneous pocket where the pump was located and were allowed to recover on a 37°C heating pad. Mice were monitored for the first 96 h post-surgery.

### Perfusion and tissue collection

At the indicated timepoints, mice were anesthetized by intraperitoneal injection of pentobarbital (50 µL, 200 mg/kg of body weight). Around 300 µL of blood was collected into an EDTA-coated syringe from the right ventricle. Mice were then perfused transcardially with ice-cold DPBS. Blood samples were spun down (5 min, 10,000 g, 4°C), and the plasma fraction was collected and kept at -80°C until further experimental use. Brains were extracted and weighed. The right hemisphere was fixed in 4% paraformaldehyde (PFA) at 4°C for 24 h before being transferred to 30% sucrose and stored at 4°C. For histopathology, brains were flash-frozen in powdered dry ice and sectioned coronally at a thickness of 50 µm using a freezing microtome (Leica, SM2010R). Sections were then stored at -20°C in a cryoprotectant solution (0.2 M DPBS, 15% sucrose, 33% ethylene glycol, made in-house) until further experimental use. The left hemisphere was dissected to isolate the cortex, hippocampus, thalamus, and cerebellum, which were then kept at -80°C until further experimental use.

For flow cytometry experiments, brains, spleens, and dura mater were collected for preparations of single-cell suspensions. All steps were performed on ice to minimize cell death, unless otherwise noted, for downstream tissue processing. After perfusion with ice-cold DPBS, the bottom of the skull was carefully removed to expose the brain. The left hemisphere was dissected to isolate the cortex and the hippocampus, which were kept in ice-cold DPBS, while the right hemisphere was drop-fixed in 4% PFA for 24 h and then transferred to 30% sucrose for histopathology. Whole spleens were similarly kept in ice-cold DPBS. Skullcaps with adhered meninges were stored in ice-cold RPMI 1640 (Gibco, 11875085) containing 2% fetal bovine serum (FBS), and the dura mater was carefully peeled from the skull under a dissecting microscope.

### Mouse brain digestion and single-cell suspension preparation

All steps were performed on ice unless otherwise noted. Dissected brain tissues (cortex and hippocampus) were transferred to 2 mL of digestion buffer containing 10 µg/mL of DNase I (Sigma-Aldrich, 11284932001) and 1 mg/mL of Collagenase IV (Sigma-Aldrich, C4-28-100MG) diluted in DPBS and then mechanically dissociated into fine pieces using surgical scissors before enzymatic digestion at 37°C for 30 min (agitated via pipetting every 15 min). Dissociated brain tissues were transferred onto a pre-wetted 70 µm strainer (Corning), mechanically homogenized with the back of a syringe plunger, and filtered with 10 mL of ice-cold DPBS. Cells were spun down (5 min, 500 g, 4°C), and the supernatant was discarded. The pellet was then resuspended with 10 mL of 40% isotonic Percoll solution for myelin removal. To prepare the 40% isotonic Percoll solution, nine parts of the Percoll stock solution (Sigma-Aldrich, P1644-1L) were first mixed with one part of 10X Hanks’ balanced salt solution (HBSS; Gibco, 14065056). Two parts of the resulting solution were then further mixed with three parts of 1X HBSS (Gibco, 14025076) to prepare 40% isotonic Percoll solution. Resuspended cells were spun down (10 min, 1,000 g, room temperature, 2 deceleration). The myelin layer and supernatant were then carefully aspirated and discarded. The remaining cell pellet was resuspended with 10 mL of DPBS for washing and spun down (5 min, 500 g, 4°C). After a final round of supernatant removal, the pellet was resuspended in 200 µL of DPBS for downstream analysis.

### Mouse dura mater digestion and single-cell suspension preparation

Meninges preparations were performed as previously described ^27^. All steps were performed on ice unless otherwise noted. Dissected dura mater was transferred to 2 mL microcentrifuge tubes prefilled with 2 mL of digestion buffer containing 0.1 mg/mL of DNase I and 0.5 mg/mL of Collagenase P (Sigma-Aldrich, 11213857001) diluted in 2% FBS/RPMI 1640. The microcentrifuge tubes were constantly shaken at room temperature for 1 h. After digestion, the cap of the microcentrifuge tube was carefully washed with 1 mL of MACS buffer (0.5% BSA (Research Product International, A30075-250.0), 2mM EDTA diluted in DPBS) onto a pre-wetted 70 µm strainer to rinse off any residual cells. The dural tissue within the microcentrifuge tubes was mechanically dissociated by pipetting up and down 15 times, and the cell mixture was filtered through the strainer. The walls of the microcentrifuge tube were further washed twice with 1 mL of MACS buffer and then passed through the filter. Remaining tissue on the strainer was mechanically homogenized using the back of a syringe plunger and rinsed with 1 mL of MACS buffer. The strainer was finally rinsed with 12 mL of MACS buffer to maximize cell recovery. Cells were spun down (6 min, 520 g, 4°C), and the supernatant was carefully discarded. The cell pellet was resuspended in 200 µL of MACS buffer for downstream analysis.

### Mouse spleen single-cell suspension preparation

Spleen preparations were performed as previously described ^27^. Briefly, spleens were transferred onto 70 µm strainers and mechanically homogenized using the back of a syringe plunger. The filters were rinsed with 10 mL of DPBS. The cell mixture was spun down (5 min, 500 g, 4°C), and the supernatant was discarded. The cell pellet was thoroughly resuspended with 2 mL of red blood cell lysis buffer (8.3 g NH_4_Cl, 1.0 g KHCO_3_, 200 µL of 0.5 M EDTA diluted in 1 L of distilled H_2_O, made in-house) and incubated at room temperature for 5 min. The lysing process was then neutralized by adding 5 mL of MACS buffer, and the suspension was spun down (5 min, 500 g, 4°C). After discarding the supernatant, the cell pellet was resuspended in 5 mL of DPBS for downstream analysis.

### Human dura single-cell suspension preparation

Samples were weighed, and divided into pieces weighing <300 mg. Each piece was finely minced with scissors in 5 mL digestion buffer in a 50-mL conical tube, and buffer was added to a final volume of 30 mL. Digestion buffer consisted of RPMI supplemented with 5% FBS, collagenase P (0.5mg/mL), and DNase I (0.1 mg/mL). Tubes were sealed with Parafilm and incubated with continuous vigorous agitation at room temperature (RT) for 90 min. Digested dura was mechanically homogenized by passing the sample ≥15 times using a 10-mL pipette pre-coated with RPMI/5% FBS and passed through a 100-μm strainer pre-wetted with 2 mL RPMI/5% FBS over a 50-mL conical tube. Tissue was further mechanically dissociated through the strainer using the plunger of a sterile 3-mL syringe, followed by two washes with 15 mL RPMI/5% FBS each. Cells were centrifuged at 520 × g for 6 min. Pellets were resuspended in ice-cold FACS buffer (PBS, 5% FBS, 2 mM EDTA, and 0.1% sodium azide) to the desired volume for downstream applications.

### Flow cytometry analysis

Single-cell suspensions prepared from the mouse brain, meninges, and spleen were process as per loaded onto a 96-well plate (200 µL per sample) for downstream applications. All incubation procedures were performed in the dark. Cells were incubated in MACS buffer supplemented with Fc blocker (purified anti-mouse CD32/CD16, diluted 1:200; Leinco, clone 2.4G2, C247) and a fixable viability dye (diluted 1:1000; Invitrogen, 65-0865-14) and were also stained with fluorescently labeled antibodies (1:200) at 4°C for 20 min to label cell surface markers (see Key Resources Table for detailed antibody catalog information). After surface staining, cells were washed once with MACS buffer, followed by fixation and permeabilization using the eBioscience Foxp3/Transcription Factor Staining Buffer Set (Thermo Fisher, 00-5523-00) per manufacturer’s instructions at room temperature for 30 min. Cells were then stained with fluorescently labeled antibodies specific to intracellular markers at room temperature for 45 min. Cells were washed once with permeabilization buffer and then resuspended in 150 µL of DPBS. For cell number quantifications, 10 µL of cell-counting beads (Invitrogen, 01-1234-42) were added to the 150 µL cell resuspension before the samples were analyzed by flow cytometry. The following formula was used to calculate cell numbers: Total cell number = (cell events × # of beads added)/bead events. Cells were acquired on a Cytek Aurora spectral flow cytometer (Cytek Biosciences, 5 L UV-V-B-YG-R) and analyzed using the FlowJo software (Tree Star).

For samples requiring *ex vivo* stimulation, single-cell suspensions were incubated with 100 µL of eBioscience Cell Stimulation cocktail (a cocktail of PMA, ionomycin, brefeldin A and monensin; Thermo Fisher, 00-4975-93) diluted 1:500 in Iscove’s Modified Dulbecco’s Medium (IMDM; Gibco, 12-440-053) on a 96-well plate in a 37°C incubator for 2 h. After incubation, cells were washed once with MACS buffer before undergoing the same surface and intracellular staining procedures as described above.

For human samples, cell suspensions were plated in a 96-well plate and incubated with 5–10 μL Human TruStain FcX (BioLegend) for 10 min, followed by surface antibody cocktails containing True-Stain Monocyte Blocker (1:100) for 30 min at 4°C. Cell viability was assessed using Zombie UV Fixable Viability Dye according to the manufacturer’s instructions. Cells were centrifuged at 520 × g for 6 min, and supernatants were removed. For intracellular staining, cells were fixed using the eBioscience Foxp3/Transcription Factor Staining Buffer Set for 30 min at RT and centrifuged at 800 × g for 6 min. Supernatants were discarded, and cells were resuspended in permeabilization buffer containing intracellular antibodies and incubated for 1 h at RT. Cells were centrifuged at 800 × g for 6 min, resuspended, and passed through a 70-μm strainer before acquisition on a FACSymphony flow cytometer (BD Biosciences). Data were analyzed using FlowJo software (Tree Star).

### Cresyl violet staining and brain volumetric analysis

Serial 50-µm-thick coronal brain sections were sampled at 300 µm intervals. The sections spanned the entire hippocampus, starting at around -1.3 mm and ending at around -3.4 mm relative to bregma (∼6-8 sections per mouse). Sections were mounted onto Superfrost Plus slides (Fisherbrand, 1255015), dried for 48 h, and then stained with cresyl violet (Electron Microscopy Sciences, 12780). Briefly, the slides were rinsed in Milli-Q H_2_O to remove any salt crystals and then incubated in 0.25% cresyl violet in Milli-Q H_2_O (titrated to pH 3.5 using 10% acetic acid) for 6 min. Slides were then rinsed in Milli-Q H_2_O to remove excess cresyl violet stain before going through a serial dehydration gradient in increasing concentrations of ethanol (50%, 70%, 90%, 95% ´ 3, 100% ´ 2; 1 min per cycle). Finally, slides were cleared in xylene for 4 min twice and then cover-slipped with Cytoseal 60 (Electron Microscopy Sciences, 18006). Sections were imaged using a Hamamatsu NanoZoomer HT at 20´ magnification.

Using the NDP.view software, the hippocampus, lateral ventricle, and entorhinal-piriform cortex were manually traced on each section by an experimenter blinded to mouse genotype and treatment group. The volume of a given region was calculated using the following formula: Volume (mm^3^) = (sum of area (mm^2^)) ´ 0.3 mm. In the event that a region of interest was missing in a certain section (for example, damaged during sectioning), the corresponding region in adjacent sections was used as an approximation for both tracing and area estimation. The thickness of the dentate gyrus (DG) granule cell layer and the piriform cortex pyramidal cell layer were quantified by drawing perpendicular measurement lines across each cell layer at two locations per section (DG granule cell layer: midpoints of the dorsal and ventral blades; Piriform cortex pyramidal cell layer: one-third and two-thirds positions along the layer’s length). Two sections, corresponding to bregma -2.8 mm and -3.1 mm, were selected for measuring the cell layer thicknesses, and the average values for each mouse were quantified.

### Immunofluorescence and imaging

For all immunofluorescence staining, two free-floating coronal brain sections corresponding to approximately bregma -1.4 mm and -2.2 mm were selected for each mouse. Detailed information on the secondary antibodies used can be found in the Key Resources Table.

For immunofluorescence staining of T cells, sections were washed three times in TBS-T (0.1% Triton X-100 (Thermo Fisher, A16046AP) diluted in Tris-buffered saline) for 10 min per wash. After washing, sections were blocked and permeabilized in a solution containing 10% normal donkey serum, 1% BSA, 0.5% Triton X-100 and, and RecombiMab anti-mouse CD16/CD32 FcR blocker (diluted 1:400 from 2 mg/mL stock; BioXCell, CP025) for 2 h at room temperature. Sections were then incubated for 72 h at 4°C with a primary antibody cocktail diluted in TBS-T containing 2% normal donkey serum and 0.2% BSA with the following antibodies: Rat anti-mouse CD3 (diluted 1:400 from 1 mg/mL stock; Leinco, C2457), rabbit anti-mouse CD8α (diluted 1:200; Invitrogen, MA5-29682), and human anti-mouse CD4 (diluted 1:50; Miltenyi Biotec, 130-125-218). After primary antibody incubation, sections were washed three times in TBS-T for 10 min per wash, before being incubated for 2 h at room temperature with a species-specific fluorescence-conjugated secondary antibody cocktail (diluted 1:500) diluted in TBS-T containing 2% normal donkey serum and 0.2% BSA. Sections were then incubated with TBS-T containing DAPI (1:10,000; Invitrogen, 62248) for 10 min at room temperature before being washed two times for 10 min per wash. Finally, sections were mounted onto Superfrost Plust slides and cover-slipped with ProLong Gold Antifade mounting media (Thermo Fisher, P36934). Slides were imaged using a Leica Stellaris 5 confocal microscope at 20´ magnification and 1,024 ´ 1,024 pixel resolution, and images of the hippocampus and entorhinal-piriform cortex were obtained for each section. For each region of interest, ∼24 µm z-stacks with a step-size of 1.5 µm were acquired.

For immunofluorescence co-stains of Iba1/MHC-II/P2ry12, sections were washed three times in TBS for 10 min per wash, followed by blocking and permeabilization in TBSx (0.25% Triton X-100 diluted in TBS) containing 10% normal donkey serum for 1 h at room temperature. Sections were then incubated overnight at 4°C with a primary antibody cocktail diluted in TBSx containing 2% normal donkey serum with the following antibodies: Goat anti-mouse Iba1 (diluted 1:750; Novus Biologicals, NB100-1028), rat anti-mouse MHC-II (diluted 1:400; BioLegend, 107603), and rabbit anti-mouse P2ry12 (diluted 1:2000; AnaSpec, AS-55043A). Following primary antibody incubation, sections were washed three times in TBS for 10 min per wash and then incubated for 2 h at room temperature with fluorescence-conjugated secondary antibodies (diluted 1:500; Invitrogen) diluted in TBSx containing 2% normal donkey serum. Sections were washed again in TBS for 10 min ´ 3, mounted, and then cover-slipped with ProLong Gold Antifade mounting media.

For immunofluorescence staining of Gfap, sections were washed and then blocked/permeabilized using the same procedures as the Iba1/MHC-II/P2ry12 co-stain. Sections were incubated with mouse anti-mouse Gfap (AF488-conjugated, diluted 1:500; Invitrogen, 53-9892-82) for 2 h at room temperature in TBSx supplemented with 2% normal donkey serum. Sections were then washed in TBS, mounted, and cover-slipped with ProLong Gold mounting media.

For Iba1/MHC-II/P2ry12 and Gfap stainings, Z-stacked images of the hippocampus and entorhinal-piriform cortex were obtained on a Leica Thunder microscope at 20´ magnification. For each region of interest, 5 z-stacks ∼2.5 µm apart were acquired.

### AT8 DAB immunohistochemistry

Two free-floating coronal brain sections corresponding to approximately bregma - 1.4 mm and -2.2 mm were selected for each mouse. Sections were washed three times in TBS for 5 min per wash and incubated with TBS containing 0.3% H_2_O_2_ (diluted 1:100 from 30% H_2_O_2_ (Thermo Fisher, H325-500) in TBS) for 10 min at room temperature. Following incubations, sections were again washed three times in TBS, blocked and permeabilized in TBSx containing 3% milk for 30 min at room temperature, and then incubated overnight at 4°C with a biotinylated anti-phospho-Tau (Ser202, Thr205) antibody (diluted 1:250; Invitrogen, clone AT8, MN1020B) in TBSx containing 1% milk. The next day, sections were washed three times in TBS for 5 min per wash, followed by incubation with the VECTASTAIN Elite ABC-HRP solution (diluted 1:400 for reagents A and B in TBS; Vector Laboratories, PK-6100), which was prepared and allowed to mix constantly on a shaker 30 min before incubation, for 1 h at room temperature. Approximately 15 min before ABC incubation was completed, DAB solution was prepared, filtered, and kept covered from light (1 DAB tablet (Sigma-Aldrich, D5905-100TAB) dissolved per 40 mL of TBS) until use. Following ABC incubation, sections were again washed three times in TBS for 5 min per wash and incubated in DAB solution with freshly added 0.01% Nickel and 0.015% H_2_O_2_ for approximately 9 min at room temperature. After the desired stain darkness was achieved, the sections were immediately rinsed in TBS to stop DAB development, followed by three washes in TBS for 5 min. Sections were then mounted onto Superfrost Plus slides and dried for 24 h. The following day, slides went through the same ethanol-xylene dehydration gradient as used in the cresyl violet stain and were then cover-slipped with Cytoseal 60. Slides were imaged using a Hamamatsu NanoZoomer HT at 20´ magnification.

### Image analysis

All z-stacked images were converted to 8-bit and collapsed via maximum intensity projection prior to downstream analysis except for colocalization analysis of Gpnmb. The hippocampus and entorhinal-piriform cortex were traced as regions of interest (ROI). All analyses were performed by an experimenter blinded to mouse genotype and treatment group.

For quantification of T-cell numbers from immunofluorescence staining, a custom pipeline was designed on the AI image analysis software AIVIA (Leica). Briefly, the DAPI and CD3 channels were used to train the software to designate a cell-shaped object as a “true” T cell only when the DAPI signal was enveloped by the CD3 staining. The algorithm was then trained to classify CD4+ and CD4-negative T cells based on the median intensity of CD4 staining within CD3+ T cells. True CD4+ T cells were designated as CD3+CD4+ cells. CD8+ and CD8-negative T cells were further classified using a similar CD8-intensity-based algorithm within CD3+CD4- cells. True CD8+ T cells were designated as CD3+CD4-CD8+ cells. All training procedures involved at least 50 cells randomly selected from multiple sections. For each ROI, the tissue volume was calculated by multiplying the area and the z-stack thickness. The T-cell densities were then quantified by dividing the cell numbers by the corresponding ROI’s volume. Only cells within the tissue parenchyma were quantified, and cells lining border tissues (leptomeninges or choroid plexus) were not counted.

Quantifications of percent area (AT8/Iba1/MHC-II/P2ry12/Clec7a/Gfap) were performed using ImageJ (NIH, v1.54p). A custom Macro was designed to apply constant thresholding for each marker across all sample sections.

### Plasma NfL measurements

Plasma samples were spun down (5 min, 10,000 g, 4°C), and 25 µL of supernatant was collected for NfL concentration measurements. Plasma NfL concentration was measured using a SIMOA NF-Light Assay Advantage kit on a Quanterix HD-X Analyzer in accordance with the manufacturer’s instructions.

### Nest-building behavior

One day before mouse euthanasia and sample collection, co-housed mice were separated and housed individually with four nestlets in each cage at 5 PM of the day (1 h before the beginning of the dark cycle). After around 16 h of overnight housing, nest-building behaviors were evaluated by an experimenter blinded to mouse genotype and treatment group. Each mouse was given a qualitative score of 1 to 5 based on the percentage of shredded nestlet materials: score = 1, nestlet shredding < 10%; score = 2, 10% < nestlet shredding ≤ 25%; score = 3, 25% < nestlet shredding ≤ 50%; score = 4, 50% < nestlet shredding ≤ 90%; score = 5, a fully built nest.

### Brain and meninges bulk RNA-seq analysis

Mice were perfused transcardially with ice-cold DPBS, and the brain and meninges were carefully extracted as described above. The cortex and hippocampus of the left hemisphere were flash-frozen on dry ice, and the dissected dura was transferred to microcentrifuge tubes containing TRIzol (Invitrogen, 15596026) and then flash-frozen in liquid nitrogen.

RNA was isolated from whole tissues using TRIzol (Invitrogen) following the manufacturer’s instructions. 2ng of RNA in 5 uL of TCL buffer (Qiagen) containing 1% betamercaptoethanol (β-ME) (Sigma) in DNA LoBind tubes (Eppendorf). Library construction, sequencing and data processing was performed according to ImmGen’s standard operating procedures (https://www.immgen.org/img/Protocols/ImmGenULI_RNAseq_methods.pdf).

The DESeq2 package ^142^ (Bioconductor) was used to normalize the raw read-counts via the median of ratios method and then converted to the GCT and CLS formats. Samples with less than 1 million uniquely mapped reads were excluded from normalization Whole-tissue RNA-seq data from meninges HP+Cortex were analyzed separately in DESeq2. Counts were normalized using DESeq2 size factors, and genes were retained when normalized counts exceeded 10 in every replicate of at least one experimental group. Differential expression was tested using Wald tests, with *P* values adjusted for multiple comparisons by the Benjamini–Hochberg method; genes with FDR < 0.05 were considered significant.

### scRNA-seq analysis

Published meningeal and brain scRNA-seq data were obtained from Chen *et al.* ^13^ and reanalyzed in Seurat. Cells with ≤500 or ≥6,000 detected genes, ≤500 or ≥20,000 RNA counts, or ≥6% mitochondrial transcripts were excluded, together with cells flagged as gene-count or dead-cell outliers. Doublets were identified sample-wise using scDblFinder and removed; putative doublets co-expressing canonical markers of distinct immune-cell lineages were additionally removed by manual inspection. Data were log-normalized to 10,000 counts per cell, and 2,000 variable features were selected using the variance-stabilizing-transformation method. TCR and BCR genes were excluded from variable-feature selection but retained in the expression matrix. Scaled variable features were used for PCA, followed by nearest-neighbor graph construction, UMAP, and graph-based clustering using 20 principal components for the full meningeal dataset. Cluster markers were identified using Seurat’s Wilcoxon rank-sum test (minimum detection fraction = 25%; log2 fold-change threshold = 0.3), with Benjamini–Hochberg-adjusted *P* values; markers with adjusted *P* < 0.05 were retained. Cell identities were assigned using canonical marker expression and supported by SingleR with the ImmGen reference and scType. Meningeal T cells were subsetted and reprocessed using 15 principal components and clustering resolution 0.5. Cytotoxic-effectorand IL-10-related scores were calculated using Seurat AddModuleScore. The cytotoxic-effector score comprised *Cd69*, *Tnf*, *Ctsw*, *Cst7*, *Fasl*, *Gzma*, *Gzmb*, *Gzmk*, *Prf1*, *Nkg7*, *Ifng*, and *Klrg1*. Cytotoxic scores in CD8_Cx3cr1 cells were compared with other T-cell clusters using one-sided Wilcoxon rank-sum tests, with Benjamini–Hochberg correction across comparisons. IL-10-related signatures were obtained from Reactome, Gene Ontology Biological Process (GOBP), BioCarta, and published signatures from Navarro Negredo *et al.* ^73^; E4-versus-TE4 IL-10 module-score comparisons used two-sided Wilcoxon rank-sum tests and were interpreted descriptively.

Pseudo-bulk analysis of Tregs: Raw RNA counts from Treg cells were aggregated within each biological replicate using Seurat’s AggregateExpression function, generating two E4 and two TE4 pseudo-bulk samples. Genes with total counts ≤10 across all pseudo-bulk samples were excluded. Differential expression was analyzed in DESeq23 using genotype as the design variable (∼ condition), and TE4-versus-E4 differences were tested using the Wald test. Positive log2 fold changes indicate higher expression in TE4 Tregs. The final script uses nominal *P* < 0.05 for pseudo-bulk gene calls and for volcano-plot visualization; these results should be treated as exploratory unless final differential-expression calls are instead based on Benjamini–Hochberg-adjusted FDR < 0.05.

### Quantification and statistical analysis

All quantifications and statistical analyses were performed using GraphPad Prism 10. Data are shown as mean ± Standard deviation (SD) unless noted otherwise. To account for the variability in disease pathology among TE4 mice, cohorts of 15-20 mice per group were included to ensure adequate statistical power for robust analyses and interpretations of disease outcomes, which was also consistent with prior studies using the same mouse model. Statistical significance was calculated by an unpaired Student’s t test (two-tailed). For multiple comparisons involving two independent variables we used two-way ANOVA, and for multiple comparisons with one independent factor the statistical significance was calculated using a one-way ANOVA. For correlation between two factors Pearson’s simple linear regression analysis was performed. * *p* <0.05, ** *p* < 0.01, \*\*\**p* < 0.001, \*\*\*\**p* <0.0001. The statistical test used in each panel is described in the figure captions.

## Key resources table

| REAGENT or RESOURCE | SOURCE | IDENTIFIER |
|---|---|---|
| Antibodies |  |  |
| Rat anti-mouse CD25 – Purified *In vivo* PLATINUM<sup>TM</sup> Functional Grade (clone PC61) | Leinco Technologies | Cat# C2845; RRID: AB_2829601 |
| Rat IgG<sub>1</sub> Isotype Control - Purified *In vivo* PLATINUM<sup>TM</sup> Functional Grade (clone GL113) | Leinco Technologies | Cat# R1379; RRID: AB_2894259 |
| Rat anti-mouse CD32/CD16 Fc block | Leinco Technologies | Cat# C247; RRID: AB_2829545 |
| Anti-mouse TCRβ, BUV737 (clone H57-597) | BD Biosciences | Cat# 612821; RRID: AB_2870145 |
| Anti-mouse CD64, PE/Cy7 (clone X54-5/7.1) | BioLegend | Cat# 139314; RRID: AB_2563904 |
| Anti-mouse CD19, BV421 (clone 6D5) | BioLegend | Cat# 115549; RRID: AB_2563066 |
| Anti-mouse CD45, BV510 (clone 30-F11) | BioLegend | Cat# 103138; RRID: AB_2563061 |
| Anti-mouse CXCR5, biotinylated (clone 2G8) | BD Biosciences | Cat# 551960; RRID: AB_394301 |
| Anti-mouse TCRγ/δ, BV650 (clone GL3) | BioLegend | Cat# 118147; RRID: AB_3083109 |
| Anti-mouse PD-1, BV711 (clone 29F.1A12) | BioLegend | Cat# 135231; RRID: AB_2566158 |
| Anti-mouse CD11c, BV785 (clone N418) | BioLegend | Cat# 117336; RRID: AB_2565268 |
| Anti-mouse Foxp3, AF488 (clone FJK-16s) | Thermo Fisher Scientific | Cat# 53-5773-82; RRID: AB_763537 |
| Anti-mouse I-A/I-E (MHC-II), PerCP/Cy5.5 (clone M5/114.15.2) | BioLegend | Cat# 107626; RRID: AB_2191071 |
| Anti-mouse T-bet, PE/Dazzle 594 (clone 4B10) | BioLegend | Cat# 644828; RRID: AB_2565677 |
| Anti-mouse CD8α, PE/Cy5 (clone 53-6.7) | BioLegend | Cat# 100710; RRID: AB_312749 |
| Anti-mouse NK-1.1, APC (clone PK136) | BioLegend | Cat# 108710; RRID: AB_313397 |
| Anti-mouse CD138, AF647 (clone 281-2) | BioLegend | Cat# 142526; RRID: AB_2566239 |
| Anti-mouse CD4, BUV395 (clone GK1.5) | BD Biosciences | Cat# 565974; RRID: AB_2739427 |
| Anti-mouse IFN-γ, AF700 (clone XMG1.2) | BioLegend | Cat# 505824; RRID: AB_2561300 |
| Anti-mouse TOX, VioB515 (clone REA473) | Miltenyi Biotec | Cat# 130-129-208; RRID: AB_2922006 |
| Anti-mouse CD25, PE (clone QA19A49) | BioLegend | Cat# 162103; RRID: AB_2894644 |
| Anti-mouse CD11b, BUV615 (clone M1/70) | Thermo Fisher Scientific | Cat# 366-0112-82; RRID: AB_3074009 |
| Anti-mouse CD38, BV421 (clone 90) | BioLegend | Cat# 102732; RRID: AB_2734153 |
| Anti-mouse CD19, BV605 (clone 6D5) | BioLegend | Cat# 115540; RRID: AB_2563067 |
| Anti-mouse CD138, BV650 (clone 281-2) | BioLegend | Cat# 142518; RRID: AB_2650927 |
| Anti-mouse CX3CR1, APC (clone SA011F11) | BioLegend | Cat# 149008; RRID: AB_2564492 |
| Anti-mouse TCRγ/δ, BV711 (clone GL3) | BD Biosciences | Cat# 563994; RRID: AB_2738531 |
| Anti-mouse CD8α, AF700 (clone 53-6.7) | BioLegend | Cat# 100730; RRID: AB_493703 |
| Anti-mouse IFN-γ, AF647 (clone XMG1.2) | BioLegend | Cat# 505814; RRID: AB_493314 |
| Anti-mouse PD-1, PE/Dazzle 594 (clone 29F.1A12) | BioLegend | Cat# 135228; RRID: AB_2566006 |
| Anti-mouse NK-1.1, Pacific Blue (clone PK136) | BioLegend | Cat# 108722; RRID: AB_2132712 |
| Anti-mouse CXCR5, BV421 (clone L138D7) | BioLegend | Cat# 145511; RRID: AB_2562127 |
| Anti-mouse amphiregulin, biotinylated (goat polyclonal) | R&D Systems | Cat# BAF989; RRID: AB_2060662 |
| Anti-mouse IL-33Rα (ST2), PE/Cy7 (clone DIH4) | BioLegend | Cat# 146609; RRID: AB_2728178 |
| Anti-mouse IL-10, AF647 (clone JES5-16E3) | BioLegend | Cat# 505016; RRID: AB_2125096 |
| RecombiMAb anti-mouse CD16/CD32 | Bio X Cell | Cat# CP025; RRID: AB_3696197 |
| Rat anti-mouse CD3, monoclonal | Leinco Technologies | Cat# C2457 |
| Rabbit anti-mouse CD8α, monoclonal | Thermo Fisher Scientific | Cat# MA5-29682; RRID: AB_2785507 |
| Human anti-mouse CD4, biotinylated, monoclonal | Miltenyi Biotec | Cat# 130-125-218; RRID: AB_2857756 |
| Goat anti-mouse AIF-1/Iba1, polyclonal | Novus | Cat# NB100-1028; RRID: AB_3148646 |
| Rat anti-mouse I-A/I-E (MHC-II), biotinylated, monoclonal | BioLegend | Cat# 107603; RRID: AB_313318 |
| Rabbit anti-mouse P2ry12, polyclonal | AnaSpec | Cat# 55043A; RRID: AB_2298886 |
| Chicken anti-mouse Iba1, monoclonal | Abcam | Cat# ab318302; RRID: AB_3741200 |
| Rat anti-mouse Dectin-1 (Clec7a), monoclonal | InvivoGen | Cat# mabg-mdect-2, RRID: AB_3753826 |
| Goat anti-mouse Osteoactivin/Gpnmb, polyclonal | R&D Systems | Cat# AF2330, RRID: AB_2112934 |
| Mouse anti-mouse Gfap, AF488, monoclonal | Thermo Fisher Scientific | Cat# 53-9892-82, RRID: AB_10598515 |
| AF Plus 405, Donkey anti-rat secondary antibody | Thermo Fisher Scientific | Cat# A48268, RRID: AB_2890549 |
| AF488, Donkey anti-rat secondary antibody | Thermo Fisher Scientific | Cat# A-21208; RRID: AB_2535794 |
| AF Plus 488, Donkey anti-goat secondary antibody | Thermo Fisher Scientific | Cat# A32814TR, RRID: AB_2866497 |
| AF Plus 594, Donkey anti-rabbit secondary antibody | Thermo Fisher Scientific | Cat# A32754; RRID: AB_2762827 |
| AF647, Donkey anti-human secondary antibody | Jackson ImmunoResearch Labs | Cat# 709-605-098; RRID: AB_2340577 |
| AF647, Donkey anti-goat secondary antibody | Thermo Fisher Scientific | Cat# A-21447 RRID: AB_2535864) |
| AF647, Donkey anti-chicken secondary antibody | Thermo Fisher Scientific | Cat# A78952, RRID: AB_2921074 |
| Anti-phospho-Tau (Ser202, Thr205) (clone AT8), biotinylated, monoclonal | Thermo Fisher Scientific | Cat# MN1020B, RRID: AB_223648 |
| Anti-human CD45, BV510 (clone HI30) | BioLegend | Cat#304036; RRID:AB_2561940 |
| Anti-human CD3, BUV737 (clone UCHT1) | BD Biosciences | Cat#612750; RRID:AB_2870081 |
| Anti-human CD4, BV711 (clone OKT4) | BioLegend | Cat#317440; RRID:AB_2562912 |
| Anti-human CD8a, PE-Cy7 (clone HIT8a) | BioLegend | Cat#300913; RRID:AB_314117 |
| Anti-human FOXP3, APC (clone 236A/E7) | Invitrogen (eBioscience) | Cat#17-4777-42; RRID:AB_10804651 |
| Anti-human CD19, BV421 (clone HIB19) | BioLegend | Cat#302234; RRID:AB_11142678 |
| Anti-human CD56 (NCAM), APC (clone 5.1H11) | BioLegend | Cat#362504; RRID:AB_2563913 |
| Anti-human CD11b, BV711 (clone ICRF44) | BioLegend | Cat#301344; RRID:AB_2563792 |
| Zombie UV387 Fixable Viability Kit | BioLegend | Cat#423125 |
| Zombie UV Fixable Viability Kit | BioLegend | Cat#423107 |
| Chemicals, peptides, and recombinant proteins |  |  |
| Artificial cerebrospinal fluid | Tocris | Cat# 3525 |
| DPBS | Thermo Fisher Scientific | Cat# 14190136 |
| RPMI 1640 medium | Thermo Fisher Scientific | Cat# 11875085 |
| DNase I | Sigma-Aldrich | Cat# 11284932001 |
| Collagenase Type IV | Sigma-Aldrich | Cat# C4-28-100MG |
| Percoll | Sigma-Aldrich | Cat# P1644-1L |
| HBSS (10X) | Thermo Fisher Scientific | Cat# 14065056 |
| HBSS (1X) | Thermo Fisher Scientific | Cat# 14025076 |
| Collagenase P | Sigma-Aldrich | Cat# 11213857001 |
| Bovine serum albumin | Research Products International | Cat# A30075-250.0 |
| 0.5 M EDTA (DNase-, RNase- & Protease-free) | Corning | Cat# 46-034-CI |
| eBioscience<sup>TM</sup> Fixable viability dye eFluor<sup>TM</sup> 780 | Thermo Fisher Scientific | Cat# 65-0865-14 |
| Streptavidin, BV605 | BioLegend | Cat# 405229 |
| IMDM | Thermo Fisher Scientific | Cat# 12440053 |
| TRIzol<sup>TM</sup> | Thermo Fisher Scientific | Cat# 15596026 |
| Cresyl fast violet | Electron Microscopy Sciences | Cat# 12780 |
| Triton X-100 | Thermo Fisher Scientific | Cat# A16046.AP |
| DAPI solution | Thermo Fisher Scientific | Cat# 62248 |
| ProLong<sup>TM</sup> Gold antifade mountant | Thermo Fisher Scientific | Cat# P36934 |
| TrueBlack® lipofuscin autofluorescence quencher | Biotium | Cat# 23007 |
| Hydrogen peroxide, 30% (Certified ACS) | Fisher | Cat# 325-500 |
| Milk powder | Research Products International | Cat# M17200–1000.0 |
| DAB tablet | Sigma-Aldrich | Cat# D5905-100TAB |
| Nickel(II) chloride hexahydrate | Sigma-Aldrich | Cat# N5756 |
| Sodium azide | Sigma-Aldrich | Cat# 71289 |
| PBS, pH 7.4 | Thermo Fisher Scientific | Cat# 10010023 |
| 0.5M EDTA, pH 8.0 | VWR | Cat# BDH7830-1 |
| Chloroform | Sigma-Aldrich | Cat# C2432 |
| 2-Propanol | Sigma-Aldrich | Cat# 190764 |
| Ethyl alcohol, Pure | Sigma-Aldrich | Cat# E7023 |
| Buffer TCL | Qiagen | Cat# 1031576 |
| Critical commercial assays |  |  |
| eBioscience<sup>TM</sup> Foxp3/Transcription factor staining buffer set | Thermo Fisher Scientific | Cat# 00-5523-00 |
| eBioscience<sup>TM</sup> Cell stimulation cocktail (plus protein transport inhibitors) (500X) | Thermo Fisher Scientific | Cat# 00-4975-93 |
| VECTASTAIN Elite ABC-HRP kit, peroxidase (Standard) | Vector Laboratories | Cat# PK-6100 |
| SIMOA NF-Light Advantage kit | Quanterix | Cat# 103186 |
| 123count eBeads | Invitrogen | Cat# 01-1234-42 |
| Deposited data |  |  |
| Bulk RNA-seq of meninges and VCortex+HP | This paper |  |
| scRNA-seq of mouse meningea T cells | Chen X. et al<sup>13</sup> | GSE221856 |
| Experimental models: Organisms/strains |  |  |
| Mouse: B6;C3-Tg(Prnp-MAPT*P301S)PS19Vle/J | Jackson Laboratory | Cat# 008169; RRID:IMSR_JAX:008169 |
| Mouse: *APOE4*<sup>flox/flox</sup> | Huynh et al. <sup>141</sup> | N/A |
| Software and algorithms |  |  |
| FlowJo v10.10 | FlowJo, LLC | RRID:SCR_008520 |
| NDP.view 2.9.25 | Hamamatsu | https://www.hamamatsu.com/jp/en/product/life-science-and-medical-systems/digital-slide-scanner/U12388-01.html |
| Aivia AI Image Analysis software | Leica | https://www.leica-microsystems.com/products/microscope-software/p/aivia/ |
| ImageJ v1.54p | NIH | RRID:SCR_003070 |
| Imaris | Oxford Instruments | RRID:SCR_007370 |
| LAS X | Leica | RRID:SCR_013673 |
| Prism 10 | GraphPad | RRID:SCR_002798 |
| DESeq2 v1.28.1 | Love et al.<sup>142</sup> | https://bioconductor.org/packages/release/bioc/html/DESeq2.html |
| R v4.2.2 | The R Foundation | https://www.r-project.org |
| Seurat v5.4.0 | Hao et al.<sup>**143**</sup> | https://satijalab.org/seurat/ |
| Other |  |  |
| ALZET Mini osmotic pump 2004 | ALZET | Cat# 0000298 |
| ALZET Brain infusion kit 3 | ALZET | Cat# 0008851 |
| Loctite cyanoacrylate gel | ALZET | Cat# 0008671 |
| Superfrost Plus slides | Fisherbrand | Cat# 1255015 |
| Cytoseal 60 | Electron Microscopy Sciences | Cat# 18006 |
| ImmEdge(R) Hydrophobic Barrier PAP Pen | Novus | Cat# NB398955 |
| Leica SM2010R sliding microtome | Leica | RRID: SCR_023950 |
| CytekBio Aurora Spectral Analyzer | Cytek Biosciences | RRID: SCR_019826 |
| Hamamatsu NanoZoomer HT | Hamamatsu | N/A |
| Leica Stellaris 5 confocal microscope | Leica | N/A |
| Leica DMi8 Thunder microscope | Leica | N/A |
| Quanterix HD-X analyzer | Quanterix | N/A |

